# Membrane depolarization overcomes heterogeneous polymyxin tolerance by inhibiting outer membrane repair

**DOI:** 10.64898/2026.12.08.770662

**Authors:** Qiulin Tan, Tongrui Yu, Kechen Xia, Xueying Xiao, Tianmin Wang

## Abstract

Polymyxins are last-resort antibiotics used to treat infections caused by key Gram-negative pathogens, and their bactericidal activity has long been considered independent of bacterial metabolic state. However, following polymyxin-induced membrane damage, bacterial repair processes that are necessarily energy-dependent may help to withstand polymyxin, yet these processes have long been overlooked. Here, we combined microfluidics and time-lapse microscopy to resolve the high-resolution dynamics of colistin-induced membrane disruption in living bacterial cells. We discovered that an emergent bacterial subpopulation phenotypically withstood colistin through membrane potential (Vₘ)-dependent repair of outer membrane (OM) damage, revealing an underappreciated link between bacterial metabolic state, Vₘ, and the efficacy of OM-targeting antibiotics. Furthermore, chemically dissipating Vₘ or directly inhibiting key proteins involved in OM repair dramatically enhanced colistin-mediated killing by compromising envelope reconstruction after treatment. Beyond improving eradication of susceptible strains, our combination strategy also sensitized clinically relevant colistin-resistant mutants. This study establishes heterogeneous, Vₘ-dependent OM repair at the single-cell level as a mechanism underlying phenotypic tolerance to colistin. These mechanistic insights illuminate potential causes of colistin treatment failure and suggest a combination therapy strategy to improve treatment outcomes and address the growing challenge of colistin resistance.

## Introduction

Metabolic dependence is a well-established feature of antibiotic-mediated bacterial killing^1,2^. β-Lactams, for example, kill rapidly growing bacterial cells more efficiently^3^, and their bactericidal activity is positively associated with cellular ATP levels^2,4^. In contrast, phenotypic tolerance and persistence are often linked to metabolic dormancy^5,6^. Bacteria can transition into a dormant state through active regulation or passive physiological responses^7,8^, enabling them to withstand environmental stresses, including antibiotic exposure. Several mechanisms have been proposed to explain these metabolic effects on antibiotic susceptibility, including antibiotic-induced, metabolism-dependent generation of reactive oxygen species (ROS)^9,10^, and disruption of the balance between cell wall synthesis and degradation^11^.

In contrast to this canonical dependence on metabolism, membrane-targeting antibiotics are widely assumed to act independently of active metabolism^12–14^. Polymyxins are the only membrane-targeting antibiotics used clinically against Gram-negative pathogens, and are often regarded as last-resort agents for life-threatening infections^15–19^. However, evidences for the metabolic independence of their bactericidal activity are conflicting. On the one hand, polymyxins can kill slowly growing or even dormant bacteria^14,20^, suggesting that their efficacy is not strictly coupled to metabolic activity. On the other hand, stationary-phase bacteria with reduced metabolic activity have been shown to exhibit greater tolerance to polymyxins than exponentially growing cells^21^. A recent study further reported that glucose supplementation enhanced polymyxin-mediated killing in stationary-phase cultures by replenishing lipopolysaccharide (LPS), the target of polymyxins^21^. These apparently conflicting observations highlight gaps in our mechanistic understanding of polymyxin-mediated killing and complicate efforts to overcome the limited efficacy often observed in vivo^17,22,23^.

Polymyxins include two therapeutic agents: polymyxin B (PmB) and polymyxin E (colistin). Both consist of a cationic cyclic peptide linked to an acyl chain^15,18,19^. These last-resort antibiotics initially bind to LPS and disrupt the outer membrane (OM)^18,19,21^. Subsequently, through mechanisms that remain poorly understood^24^, they compromise cytoplasmic membrane integrity, ultimately leading to cell death^17,18,25^. Despite this coarse-grained mechanistic framework, the precise dynamics of the presumed metabolism-independent membrane disruption induced by polymyxins and its potential interplay with some energy-dependent processes, including membrane repair, remain largely unresolved. Investigating polymyxin-triggered membrane damage dynamics and cellular responses using high-resolution approaches may help reconcile conflicting evidence regarding the metabolic dependence of polymyxin efficacy. The resulting insights could guide the development of new therapeutic strategies.

Membrane potential (Vₘ) is a conserved feature of bacterial physiology and is closely linked to energy metabolism^26^. It has been shown to influence bacterial susceptibility to a variety of antibiotics^27–30^. However, most of these antibiotics act on intracellular targets, with proposed mechanisms involving Vₘ-dependent changes in magnesium homeostasis^28^, ROS production^29^, and dysfunctional ATP synthesis^30^. Whether Vₘ also modulates the efficacy of OM-targeting antibiotics such as polymyxins, and particularly, how Vₘ-dependent cellular responses influence the dynamics of polymyxin-induced membrane disruption has yet to be elucidated.

In this context, by modulating V_m_, we aimed to probe the interplay between polymyxin-induced membrane disruption and energy-dependent envelop reconstruction. Using a microfluidics-based platform for high-resolution monitoring of membrane integrity, we identified an emergent *Escherichia coli* (*E. coli*) subpopulation that employed V_m_-dependent OM repair to counteract colistin-induced membrane damage. This single-cell phenotypic heterogeneity conferred energy-dependent tolerance to these last-resort antibiotics. Notably, metabolically active cells exhibited greater colistin tolerance owing to their enhanced capacity for envelope repair, distinct from the canonical model of dormancy-associated tolerance. Building on this mechanistic insight, we demonstrated that OM repair inhibitors, even at doses far below their minimal inhibitory concentrations (MICs), substantially inhibited heterogeneous colistin tolerance at the single-cell level and also helped to overcome colistin resistance conferred by clinically relevant genetic modifications across multiple life-threatening bacterial pathogens.

## Results

### V_m_ depolarization uniquely enhanced bacterial sensitivity to colistin

To systematically investigate how Vₘ depolarization affects bacterial susceptibility to antibiotics with different cellular targets, using *Escherichia coli* as our model, we depolarized bacterial V_m_ via CCCP and treated the cells with antibiotics comprehensively targeting a variety of crucial cellular components. We found that CCCP-induced Vₘ depolarization reduced bacterial susceptibility to most antibiotics, consistent with previous reports that halted metabolism led to tolerance^5,6^, but unexpectedly increased susceptibility to colistin (**Fig. 1a**).

**Fig. 1.**
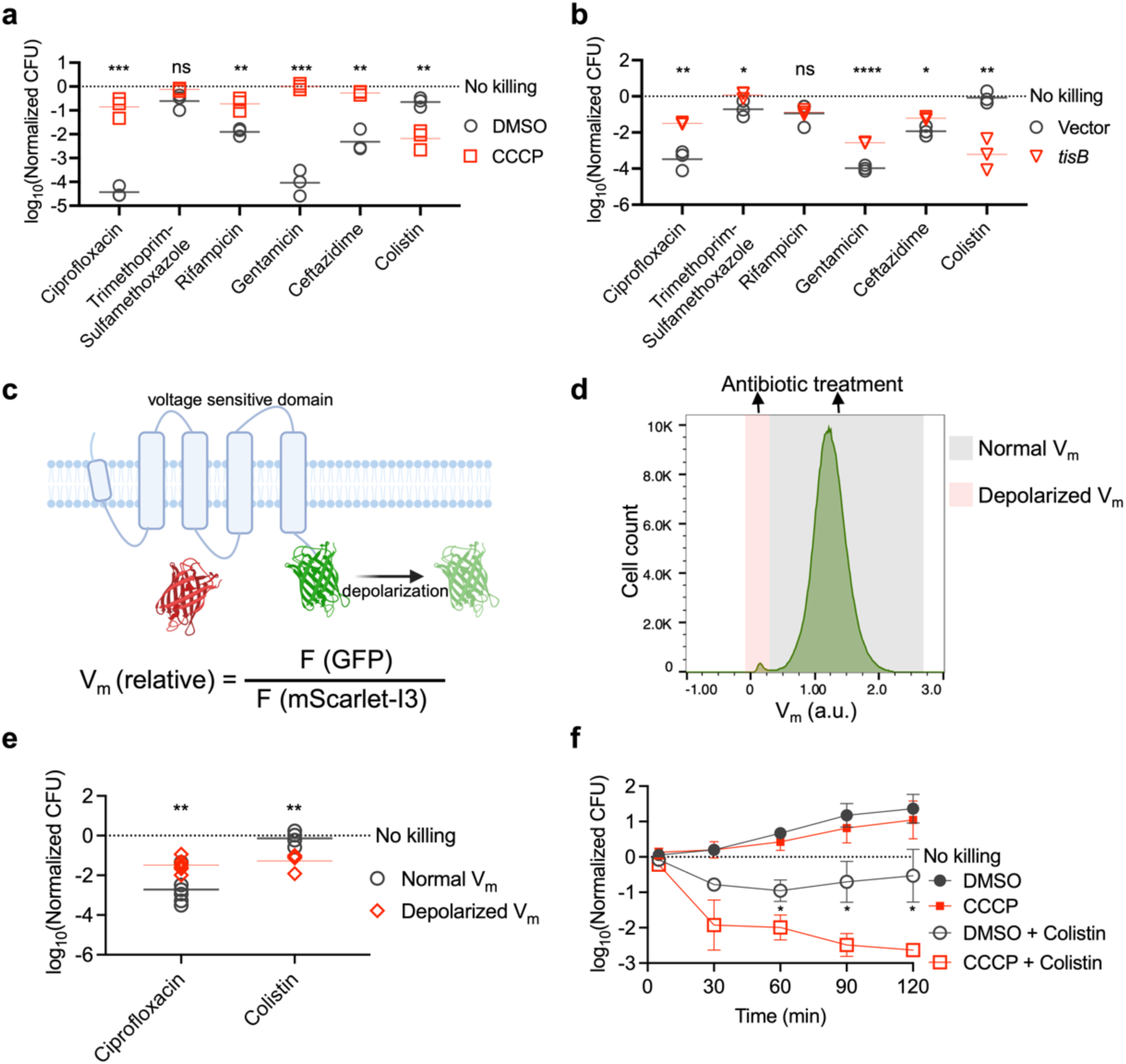
Vm depolarization increased bacterial survival during ciprofloxacin and gentamicin treatment, but conversely enhanced bacterial susceptibility to colistin. **a,** Survival assay of *E. coli* after 2 h of treatment with antibiotics targeting different cellular processes in the presence of 50 μM CCCP, a depolarizing agent. Antibiotics were used at 1–5 × MIC, with the following concentrations: ciprofloxacin, 0.125 μg/mL; trimethoprim plus sulfamethoxazole, 2 + 38 μg/mL; rifampicin, 50 μg/mL; gentamicin, 20 μg/mL; ceftazidime, 0.5 μg/mL; and colistin, 0.25 μg/mL. n = 3. **b,** Survival assay of *E. coli* after 2 h of antibiotic treatment with Vm depolarized by TisB overexpression. Antibiotic concentrations were the same as those used in panel **a**. n = 3. **c,** Schematic of the optimized Vm probe eViBac. Upon Vm depolarization, GFP fluorescence signal decreased, while the mScarlet-I3 was used to normalize protein expression variations among individual cells. The relative Vm of each cell was calculated as the ratio of GFP/mScarlet-I3 fluorescence signals. The schematic in panel **c** was created with BioRender (https://biorender.com). **d, e,** Two cell subpopulations with heterogeneous Vm exhibited different antibiotic tolerance. **d,** *E. coli* cells carrying the eViBac were separated by FACS into depolarized and normal Vm subpopulations. Approximately 1 × 10⁶ cells from each subpopulation were sorted directly into liquid medium containing different antibiotics, followed by a 2 h survival assay. **e,** *E. coli* survival was measured using the experimental procedure described in panel **d** with ciprofloxacin (0.03 μg/mL, n = 6), or colistin (0.04 μg/mL, n = 4). **f,** Time-course survival assay of CCCP-treated (20 μM) depolarized cells during colistin treatment. Data were presented as the mean ± SD, n =3. Antibiotic killing was calculated as the endpoint cell number normalized to the cell number at 0 h and is shown on a logarithmic scale. For **a, b, and e**, two-tailed unpaired t-tests were used; for **f**, two-way repeated-measures ANOVA was used, with time and CCCP treatment as the two tested factors. * *p* < 0.05; ** *p* < 0.01; *** *p* < 0.001; **** *p* < 0.0001; ns, not significant.

Besides chemically depolarizing Vₘ via CCCP, we also tested the effect of genetically depolarized Vₘ on drug efficacy. Here, we turned to TisB, which was known to depolarize V_m_ by acting as membrane-inserting, pore-forming toxin that increased ion permeability^31^. Depolarizing bacterial Vₘ via TisB overexpression led to compromised efficacy to all tested drugs except colistin (**Fig. 1b**). These results were consistent with those obtained by depolarizing Vₘ using CCCP (**Fig. 1a**).

The abovementioned assays explored the impact of Vₘ depolarization at the bulk level. Interestingly, previous works revealed stochastic spiking of membrane voltage among bacterial cells^27,28,30,32^. Inspired by this, we next asked whether or not inherent variation of cellular Vₘ also contributed to drug sensitivity at the single cell level. To discriminate the subpopulation with depolarized Vₘ at the single cell level, we comprehensively optimized the sensitivity of a previously developed bacterial Vₘ probe, ViBac^27^, by rationally enhancing its inner membrane (IM) localization (**Fig. 1c and Extended Data Fig. 1a**). Characterization of the engineered probe showed improved membrane localization and thereby substantially increased sensitivity in response to V_m_ perturbation (**Extended Data Fig. 1b–h**). This optimized probe was hereafter referred to as eViBac.

Indeed, flow cytometric analysis revealed the presence of a minor subpopulation (0.6%) with depolarized Vₘ within the bacterial population. We separated this depolarized subpopulation from the main population with normal Vₘ via fluorescence-assisted cell sorting (FACS), and then measured the antibiotic susceptibility of each subpopulation (**Fig. 1d**). The depolarized subpopulation showed reduced susceptibility to ciprofloxacin, but increased susceptibility to colistin (**Fig. 1e**), consistent with the bulk-level results. These results suggested that heterogeneity in cellular Vₘ might contribute to the emergence of antibiotic-persistent subpopulations in a drug-dependent manner.

Together, using chemical and genetic perturbation at the bulk level, as well as engineered eViBac sensor at the single-cell level, we systematically investigated the role of Vₘ in the bactericidal effects of antibiotics. Our results showed that depolarized bacteria exhibited reduced susceptibility to most antibiotics but, unexpectedly, increased susceptibility to colistin.

### V_m_-associated OM repair underpinned heterogeneous colistin tolerance at the single-cell level

We next explored the mechanisms underlying the selective enhancement of colistin efficacy by V_m_ depolarization. The first clue regarding this mechanism came from the killing dynamics experiments. Unexpectedly, colistin exhibited the strongest killing effect after 1 h of treatment (90% reduction in viable counts, mimicking in vivo conditions^22,23,33,34^, see **Discussions**), followed by the rebound growth of a resilient subpopulation (**Fig. 1f**). We experimentally confirmed that these resilient cells were not resistant mutants (**Extended Data Fig. 2**), indicating that bacteria engaged a phenotypical resilience to cope with colistin. To investigate this rebound mechanism, as membrane damage was the primary mode of action for colistin, we turned to depict the damage dynamics to outer and cytoplastic membrane upon colistin treatment. Here, we engineered a fluorescence reporter that simultaneously monitored OM and IM damage; whose disruption was indicated by the decrease of red (mScarlet-I3 in periplasm) and green (sfGFP in cytoplasm) fluorescence signals, respectively (**Fig. 2a, b**). Using a customized mother-machine microfluidic device^35,36^ combined with time-lapse microscopy, we monitored the membrane damage dynamics for hundreds of cells upon the onset of colistin in the presence or absence of CCCP (**Fig. 2c**).

**Fig. 2.**
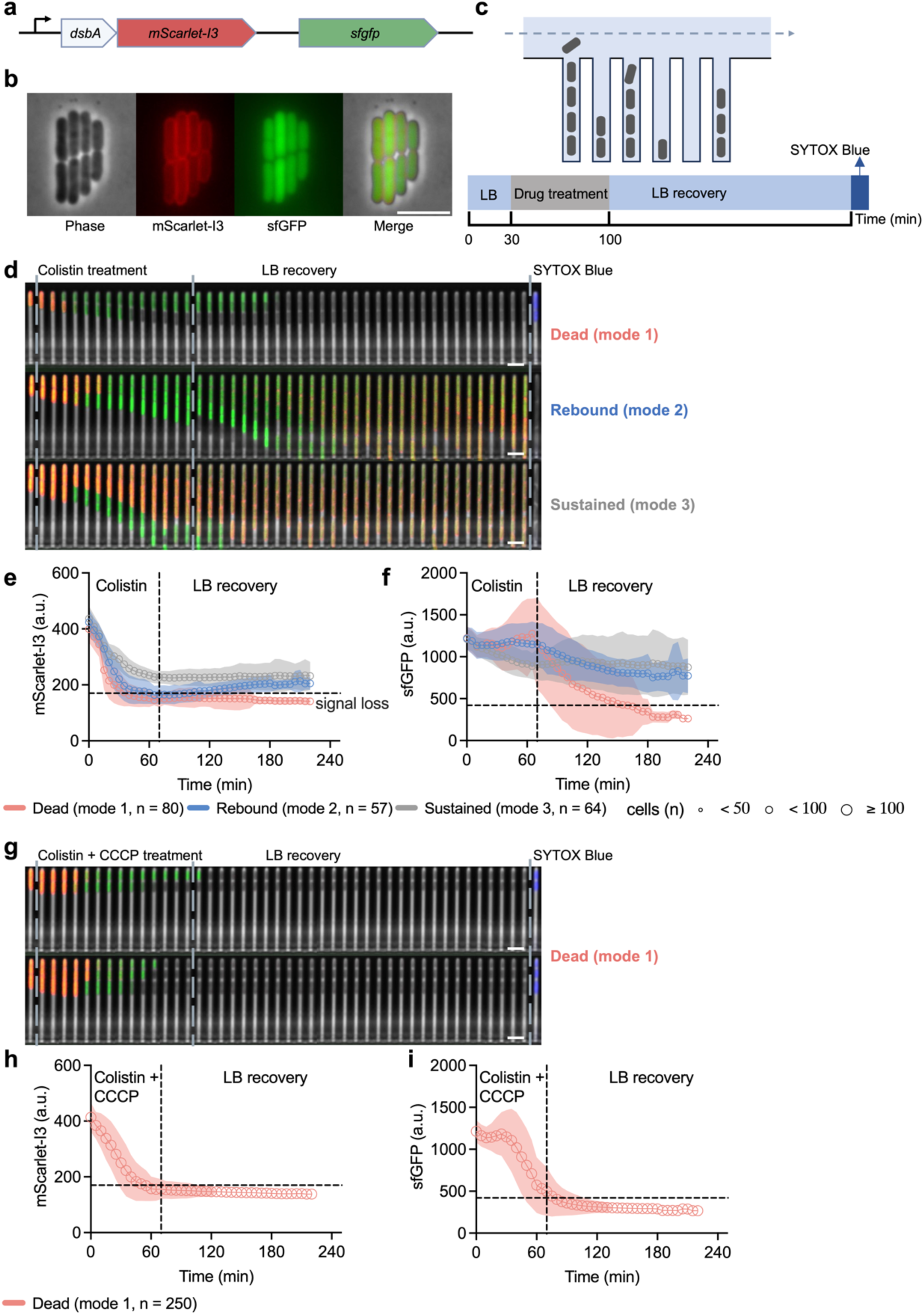
Microfluidic time-lapse microscopy revealed that a resilient subpopulation repaired colistin-triggered OM damage, and that V_m_ depolarization disrupted this repair process. **a,** Schematic of the genetic construct encoding the fluorescent reporter to monitor outer and inner membrane damage. The DsbA signal peptide directed the fast-maturing red fluorescent protein mScarlet-I3 to the periplasm. Upon OM damage, the protein leaked out and the red fluorescence was lost. sfGFP was localized in the cytoplasm; upon IM damage, the green fluorescence was lost. **b,** Fluorescence microscopy images of the outer and inner membrane damage reporter. **c,** Schematic of the microfluidics-based time-lapse microscopy. A mother machine microfluidic device was used for imaging inner and outer membrane damage dynamics during colistin treatment (1 μg/mL). **d,** Single-cell traces during colistin treatment revealed three distinct cell fates, representing dead cells with disrupted OM and IM (mode 1), resilient cells with repaired OM (mode 2) and sustained OM integrity (mode 3), respectively. **e, f,** Quantification of membrane damage triggered by colistin. Red, blue and grey indicated mode 1 (n = 80), mode 2 (n = 57) and mode 3 (n = 64), respectively. Here, **e** showed OM damage, and **f** quantified IM damage. **g,** Single-cell traces of colistin combined with 20 μM CCCP. Representative results were shown, in which only one cell fate, mode 1, was observed. **h, i,** Quantification of membrane damage triggered by colistin and CCCP (n = 250). Similarly, **h** showed OM damage, and **i** quantified IM damage. For **d and g,** the results were presented as merged images of phase contrast, mScarlet-I3, and sfGFP channels. SYTOX Blue staining was performed at the end of the experiment to indicate dead cells, and the results are presented as merged images of phase contrast and SYTOX Blue as the last frame. For **e, f and h, i**, the vertical dashed line indicated the removal of drugs. The horizontal dashed line indicated the threshold to identify complete membrane disruption, which is defined as 1.2 times the background signal. Curves represented the mean, and shaded areas indicated mean ± SD. Each experiment was performed with three independent biological replicates. Data from all replicates were pooled for statistical analysis, and representative cell traces were shown in **d** and **g**. **b, d, g,** scale bars, 5 μm. For **d and g**, images were acquired every 5 min.

Remarkably, in the absence of CCCP and thereby normal V_m_, three types of cellular subpopulations emerged during colistin treatment (**Supplementary Movie 1**). Particularly, the major subpopulation (account for 39.8%, mode 1) was ultimately killed by colistin-triggered outer and subsequent IM damage, while two subpopulations finally survived in colistin treatment. Intriguingly, these two survived subpopulations both exhibited repair of the damaged OM, which gave rise to rebound (28.4%, mode 2) and sustained OM integrity (31.8%, mode 3), respectively (**Figure 2d–f and Supplementary Fig. 1**). Crucially, surviving cells maintained their IM integrity throughout the observation period, indicating the fatal role for IM damage contributing to cell death (**Figure 2d, f**). Consistent with the membrane damage dynamics, we observed division and negative SYTOX-Blue staining for survived cells (mode 2/3), while dead cells (mode 1) showed no division and positive staining signal after removal of colistin (**Figure 2d, Extended Data Fig. 3a**). Therefore, we concluded that these two modes of survival involving OM repair accounted for the rebound growth observed in the killing dynamics after 1 h of drug treatment (**Figure 1f**).

In contrast, if CCCP was added to depolarize Vₘ, these two modes of survived subpopulations completely disappeared and only the mode 1 cells exhibiting OM/IM integrity loss was observed (**Figure 2g–i**). The membrane damage dynamics resembled those observed in mode 1 cells without CCCP treatment, which showed rapid OM disruption followed by loss of IM integrity (**Figure 2g–i**). The disappearance of survived subpopulations capable of OM repair in the presence of CCCP thereby suggested that active OM repair was associated with Vₘ. Notably, depolarizing Vₘ also substantially accelerated subsequent IM damage (**Extended Data Fig. 3b–d**), which indicated that timely repairing damaged OM was essential for maintaining IM integrity. Indeed, complete IM disruption mainly occurred after colistin removal (**Figure 2d, 2f and Extended Data Fig. 3b**), indicating that, once OM damage occurred, subsequent IM damage was largely spontaneous and independent of colistin (**Supplementary Note 1 and 2**). Hence, we summarized that colistin disrupted bacterial OM at an early stage. Among all cells, timely repair of damaged OM in a Vₘ-associated manner enabled bacteria to recover and survive; otherwise, subsequent IM disruption led to ultimate cell death.

### Genetically and chemically disrupting V_m_-dependent OM repair boosted colistin efficacy

To systematically dissect how OM repair contributed to colistin efficacy at molecular level, we next adopted genome-scale genetic screening based on a previously established CRISPR interference (CRISPRi) platform^37^. To identify gene knockdowns that altered colistin’s bactericidal activity in a Vₘ-dependent manner, we introduced a redesigned genome-wide sgRNA plasmid library (**Methods**) into cells carrying a chromosomally integrated, inducible dCas9, and next treated them with colistin (**Fig. 3a**). Notably, to dissect the role of OM biosynthesis and transport pathways to colistin sensitivity, where many genes were essential, we adopted a computational method^38^ to incorporate mismatch gRNAs with compromised activities targeting all essential genes across the genome (**Methods**). The reliability of this strategy was validated by the tailored, partial depletion of these essential genes after CRISPRi induction (**Supplementary Fig. 2**).

**Fig. 3.**
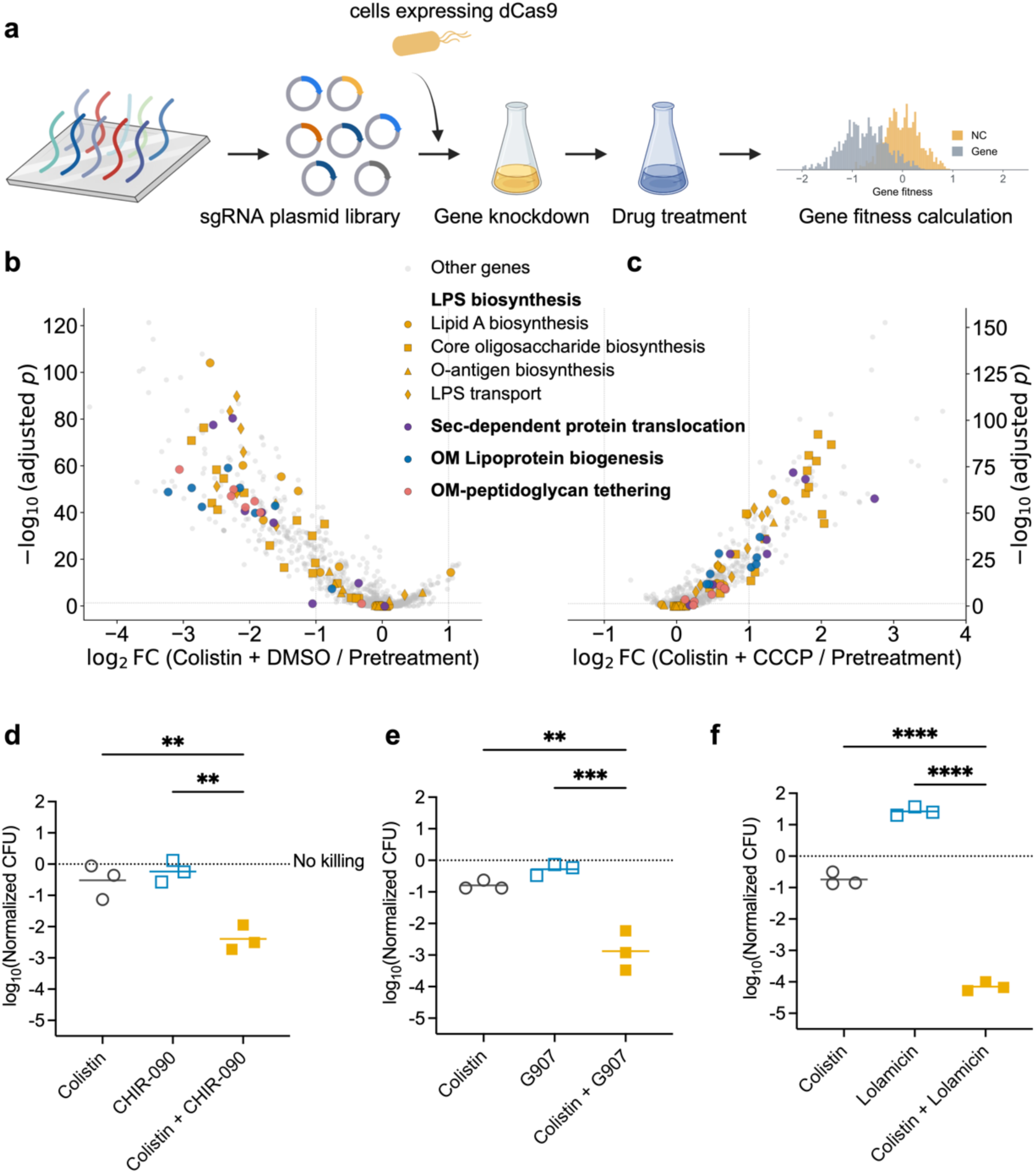
Genetic screening and chemical inhibitors disrupted V_m_-dependent OM repair and thereby enhanced colistin efficacy. **a,** Workflow of the genetic screening experiment. A genome-wide sgRNA plasmid library targeting *E. coli* was constructed, with single-base mismatch sgRNAs designed for essential genes. The plasmid library was transformed into *E. coli* carrying a chromosomally integrated dCas9. After induction of dCas9 expression, cells were treated with the indicated drugs, followed by NGS analysis to determine gene fitness. The workflow in panel **a** was created with BioRender (https://biorender.com). **b,** Fitness volcano plot of all genes from the genetic screen shown in **a** after treatment with 0.25 µg/mL colistin for 2 h. **c,** Fitness volcano plot of all genes after combined treatment with 0.25 µg/mL colistin and 50 µM CCCP for 2 h. **d–f,** Survival assay for exponential-phase bacteria after 2 h of combined treatment with 0.25 µg/mL colistin and **d,** CHIR-090 (0.125 µg/mL; MIC, 0.125 µg/mL), an inhibitor of LpxC; **e,** G907 (8 µg/mL; MIC, 8 µg/mL), an inhibitor of the MsbA; **f,** lolamicin (0.25 µg/mL; MIC, 1 µg/mL), an inhibitor of the LolCDE complex. For **b** and **c**, two independent biological replicates were performed. Statistical significance was determined using a two-sided unpaired t-test, followed by Storey–Tibshirani correction to calculate adjusted *p* values. For **d–f**, three independent biological replicates were performed. One-way ANOVA followed by Tukey’s multiple comparisons test was used. ** *p* < 0.01; *** *p* < 0.001; **** *p* < 0.0001.

When the library was treated by colistin alone, knockdown of genes involved in three major categories of OM-specific components, namely, LPS, OM lipoprotein, as well as elements that anchored OM to other envelop structures (cell wall and IM) (**Supplementary Table 1** for gene list), consistently reduced fitness after colistin treatment (**Fig. 3b, Extended Data Fig. 4a and Supplementary Fig. 3a**). Moreover, the fitness reductions associated with these essential genes were specifically dependent on colistin treatment (**Supplementary Fig. 3b**). Here, note that lipoprotein transport directly depended on Vₘ via the canonical *sec* pathway^39^; while other processes such as LPS biosynthesis and transport to OM outer leaflet were ATP-driven and thus indirectly relied on Vₘ through its contribution to the proton motive force that drove ATP synthesis^40,41^. Indeed, using a *lpp*-*mScarlet* fusion reporter, we further confirmed that OM lipoprotein biogenesis was Vₘ-dependent and therefore inhibited by CCCP (**Extended Data Fig. 5**). We further ruled out the possibility that changes in Vₘ altered bacterial susceptibility to colistin by affecting drug entry into cells via porins or its export via efflux pumps (**Supplementary Fig. 4**).

Given these results, we hypothesized that CCCP-mediated Vₘ depolarization disrupted the energy supply required for OM repair, so that knocking down those genes involved in OM biosynthesis would no longer affect fitness during colistin treatment in the presence of CCCP. To test this, we used the same experimental workflow (**Fig. 3a**) to treat genetically perturbed cells with a combination of colistin and CCCP. Intriguingly, rather than exhibiting no fitness change, knockdown of these genes instead reversed the phenotype, reducing colistin-mediated killing (**Fig. 3c, Extended Data Fig. 4a, Supplementary Fig. 3c**). We attributed this reversal in the presence of CCCP to a reduction in LPS binding sites available for colistin to exert bactericidal effects (see **Discussion and Supplementary Note 3**). Hence, the opposite fitness effects of OM biosynthesis gene knockdowns in the presence or absence of CCCP further supported the pivotal role of Vₘ-dependent OM repair in alleviating colistin-mediated killing.

Besides genetic perturbation introduced before colistin treatment, we also adopted chemical perturbations to inhibit key proteins involved in the synthesis or transport of crucial OM components. These inhibitors were administered concurrently with colistin. Moreover, unlike high toxicity of CCCP, these newly developed compounds had potential for clinical translation as combination therapies to enhance colistin efficacy. Here, we adopted the LpxC inhibitor CHIR-090, which targets LPS biosynthesis^42^, the MsbA inhibitor G907, which blocks LPS transport^43^, or lolamicin, an inhibitor of the LolCDE complex involved in OM lipoprotein transport^44^. None of these drugs showed bactericidal effect alone at the concentrations tested here, but combining colistin with any one of them synergistically enhanced colistin-mediated killing (**Fig. 3d–f**). Similar results were obtained using stationary-phase bacteria at a higher cell density (**Extended Data Fig. 6a–f**). The synergistic effects of drug combinations, were thereby consistent with those observed in the genetic screen (**Figure 3b, Extended Data Fig. 4a**), where genetically inhibiting V_m_-dependent OM repair enhanced bactericidal effects of colistin. To test this strategy for eradicating other critical Gram-negative pathogens, we targeted lipoprotein biogenesis, which does not deplete colistin binding sites (see **Supplementary Note 3**). In *Klebsiella pneumoniae* (*K. pneumoniae*), whose LolCDE complex is highly conserved relative to that of *E. coli*^44^, lolamicin synergized strongly with colistin across a range of concentrations (**Extended Data Fig. 7a, b**). In *Acinetobacter baumannii* (*A. baumannii*), which harbors a more distantly related LolDF complex responsible to lipoprotein trafficking, lolamicin was ineffective^44^. We therefore turned to abaucin, an inhibitor of the LolDF complex recently identified through a visual screening approach^45,46^. Consistent with our hypothesis, abaucin acted synergistically with colistin at a variety of concentrations to eradicate *A. baumannii* (**Extended Data Fig. 7c, d**).

Together, these results showed that genetically disrupting processes essential for OM repair, or chemically limiting the supply of materials required for repair, both increased the bactericidal activity of colistin. This enhancement was repressed or even reversed once the Vₘ-dependent energy supply for OM repair was blocked. Hence, these findings demonstrated that colistin-triggered OM damaged could be repaired through a Vₘ-dependent process essential for ultimate cell survival, and disrupting this repair process could offer a clinically relevant strategy for potentiating colistin-mediated killing.

### Inhibiting OM repair after colistin treatment amplified drug-triggered envelop damage

In previous experiments, OM repair was disrupted either before or during colistin treatment. Given the critical role of V_m_-dependent OM repair in bacterial survival upon colistin exposure, we further hypothesized that inhibiting this process even after colistin treatment might still boosted cell killing via impairing envelop reconstruction essential for recovery. To test this, we first treated cells with colistin or not for 1 h, then removed colistin by centrifugation, next plated the cells on LB agar plates containing different inhibitors for OM repair (**Figure 4a**). The results showed that, compared with inhibitor-free plates, survival of colistin-treated cells significantly dropped on plates containing CCCP, CHIR-090, G907, or lolamicin (**Figure 4b**). In contrast, at the concentrations tested, these inhibitors did not affect the survival of bacteria that had not been exposed to colistin. Similar results were obtained using stationary-phase bacteria with higher cell density (**Extended Data Fig. 6g**).

**Fig. 4.**
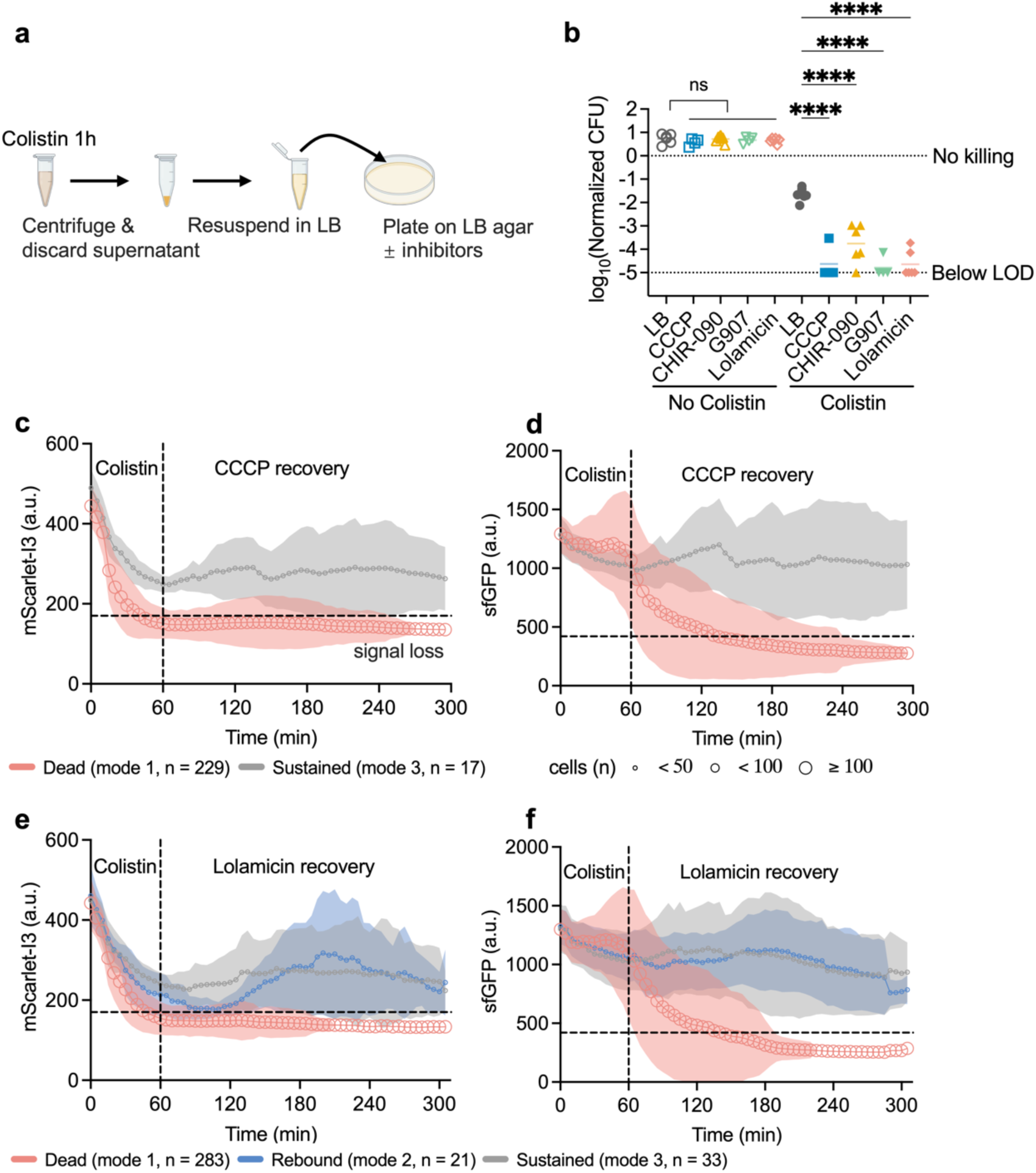
Inhibiting OM repair after colistin treatment still amplified drug-triggered envelop damage. **a, b,** During the cell recovery phase after colistin treatment, chemically inhibiting OM repair still greatly enhanced the bactericidal effect of colistin. **a,** Workflow, exponential-phase cells were treated with 0.25 µg/mL colistin for 1 h, followed by centrifugation to remove colistin. Cells were then plated on LB agar containing inhibitors at concentrations that did not affect normal bacterial growth, and survival was determined. The workflow in panel **a** was created with BioRender (https://biorender.com). **b,** Survival assay using the experimental procedure shown in panel **a**. The inhibitor concentrations in LB agar plates were as follows: CCCP, 20 µM; CHIR-090, 0.03125 µg/mL; G907, 0.8 µg/mL; lolamicin, 0.25 µg/mL. LOD indicated the limit of detection. **c-f**, Microfluidics combined with microscopy revealed the dynamics of membrane damage following the inhibition of OM repair after colistin treatment. Cells were first treated with 1 µg/mL colistin for 1 h in the microfluidic device, and then recovered in LB supplemented with 20 µM CCCP shown in **c, d,** and 0.25 µg/mL lolamicin shown in **e, f. c, e,** mScarlet-I3 signal indicated OM damage; **d, f,** sfGFP signal indicated IM damage. As Fig. 2, Red indicated mode 1 dead cells (n = 229 in **c, d**; n = 283 in **e, f**); blue indicated mode 2 resilient cells with damaged OM ultimately repaired (n = 0 in **c, d**; n = 21 in **e, f**); and grey corresponded to mode 3 survived cells with sustained OM integrity (n = 17 in **c, d**; n = 33 in **e, f**). The horizontal and vertical dashed lines were defined the same as Fig. 2. For **b**, at least four independent biological replicates were performed. One-way ANOVA followed by Dunnett’s multiple comparisons test was used. For **c–f**, three independent biological replicates were performed for each experiment. Curves represented the mean, and shaded areas represented mean ± SD. **** *p* < 0.0001; ns, not significant.

Having established that inhibiting OM repair after colistin treatment impeded cellular recovery, we next monitored the membrane damage dynamics by sequentially applying colistin and OM-repair inhibitors in the microfluidic system described above (**Figure 2a–c**). Here, we switched colistin to CCCP or lolamicin during the recovery stage. In contrast to inhibitor-free negative control (**Figure 2d–f**, mode 1/2/3 accounted for 39.8%, 28.4% and 31.8%), both inhibitors substantially decreased the proportion of surviving mode 2/3 cells, which exhibited rebound or sustained OM integrity, respectively (**Figure 4c–f, Extended Data Fig. 8a–c**). Particularly, CCCP treatment completely depleted mode 2 cells with rebound OM integrity, while the proportion of mode 3 (sustained OM integrity) was decreased to 6.3% (**Figure 4c, d**); Lolamicin treatment during the recovery phase reduced the proportion of mode 2/3 cells to 6.0% and 9.5%, respectively (**Figure 4e, f**). Interestingly, we also identified an emergent category of cells (8.6% in CCCP and 3.4% in lolamicin group) assumed to have moderate but still fatal OM/IM loss compared with the canonical mode 1 cells (**Extended Data Fig. 8b–g and Supplementary Note 1**). In addition to decreasing the proportions of survived mode 2/3 cells, inhibiting OM repair during the recovery stage also substantially shortened the intervals from OM integrity loss to subsequent IM damage and cell death in mode 1 cells (**Extended Data Fig. 9**).

Together, these results further demonstrated that, even after colistin removal, disruption of OM repair still severely impaired the envelop recovery and thereby decreased cellular survival, underscoring the crucial role of Vₘ-dependent OM repair in reconstructing envelop integrity following colistin exposure.

### Inhibition of OM repair resensitized clinically relevant mutants resistant to colistin

Although resistance to colistin was less frequent than most other clinically relevant antibiotics, it remained a threat to its application as a last-resort drug^15–18^. Clinically, the most common mechanism of colistin resistance was OM modification. Particularly, bacteria acquired resistance by modifying normally negatively charged components such as LPS, thereby weakening the interaction between positively charged colistin and the OM^15,17^. We asked whether the OM repair inhibition strategy could be adopted to rescue the therapy failure caused by colistin-resistant mutants. Here, we turned to *mcr-1* gene and *basS* mutations, which represented the most prevalent mechanisms of colistin resistance acquired through horizonal gene transfer and spontaneous mutation, respectively^47,48^.

First, we constructed an inducible *mcr*-1 expression plasmid and transformed it into the *E. coli*. Moderate induction of *mcr*-1 expression conferred strong colistin resistance (**Supplementary Fig. 5**). In parallel, through multiple rounds of laboratory evolution, we obtained a resistant strain carrying a sole BasS R93P mutation and confirmed it by genome resequencing and Sanger sequencing (**Supplementary Fig. 5**). Using these resistant mutants, we then quantified the potential synergistic effects of combining colistin with OM repair inhibitors, including the depolarizing agent CCCP or the OM repair inhibitors CHIR-090, G907, and lolamicin. Here, we assessed the synergistic effect on bacterial growth using a standard checkerboard assay by combining varying concentrations of colistin and OM repair inhibitors. We found that depolarization, as well as treatment with G907 or lolamicin, substantially restored colistin susceptibility in the resistant MCR-1 and BasS R93P strains to colistin at only sub-MIC concentrations. Among these interventions, lolamicin exhibited the strongest synergy with colistin, achieving complete growth inhibition with just 0.5 μg/mL colistin and 0.125 μg/mL lolamicin (**Fig. 5a–h**). In contrast, the LpxC inhibitor CHIR-090 exhibited only additive, rather than synergistic effect (**Figure 5b, f**) (see **Discussions and Supplementary Note 3** for explanation).

**Fig. 5.**
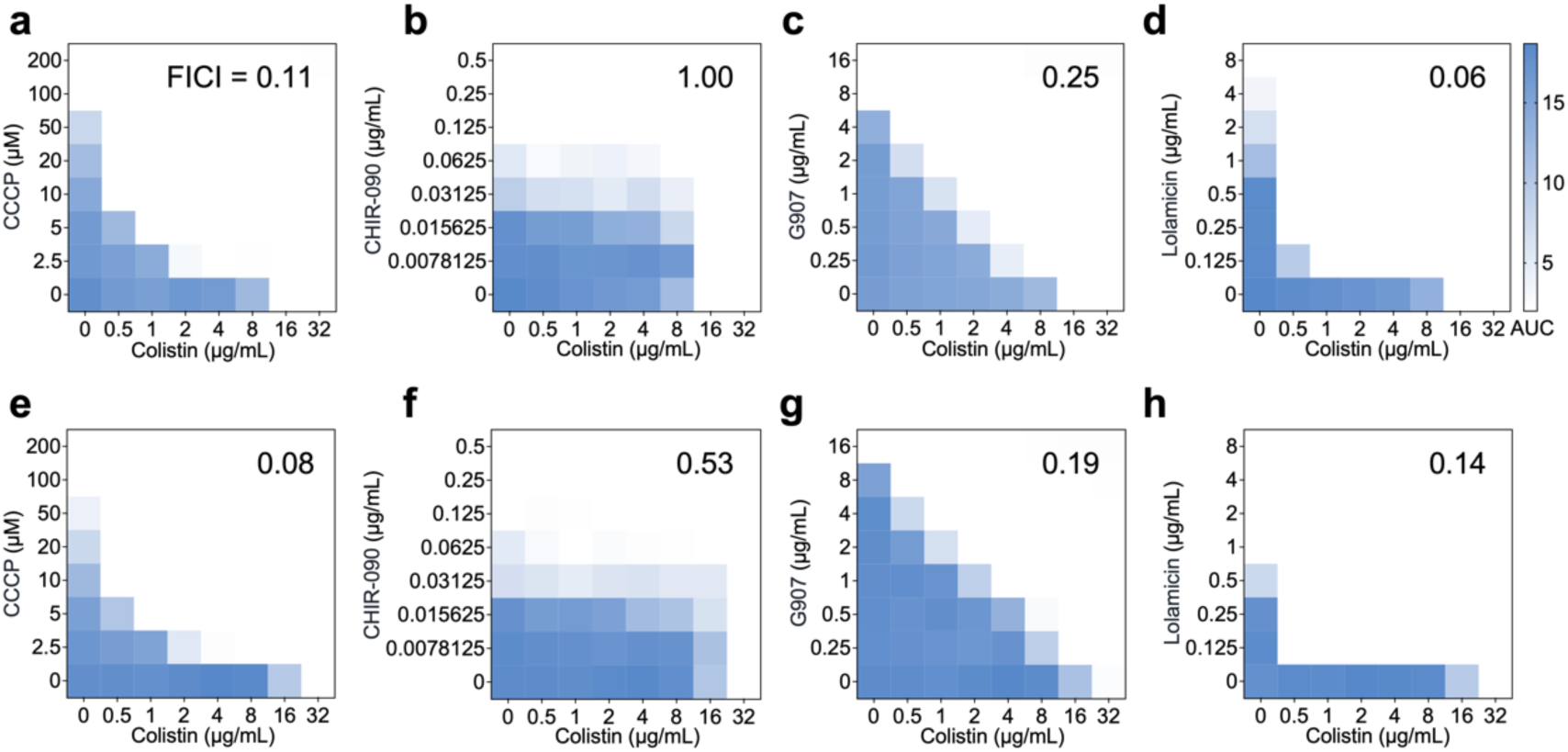
V_m_ depolarization or OM biogenesis inhibitors resensitized clinically relevant mutants resistant to colistin. **a–d,** Checkerboard assays to test the synergistic effect for the combination between colistin and different OM-repair inhibitors in *E. coli* expressing the colistin-resistance gene *mcr-1*. **a,** The depolarizing agent CCCP. **b,** CHIR-090, an inhibitor of LpxC. **c,** G907, an inhibitor targeting the MsbA. **d,** Lolamicin, an inhibitor targeting the LolCDE complex. **e–h,** Checkerboard assays of colistin combined with different inhibitors in the colistin-resistant *E. coli* BasS R93P strain. **e,** CCCP. **f,** CHIR-090. **g,** G907. **h,** Lolamicin. Each experiment was performed with three independent biological replicates, and representative results were shown. Each cell in the heatmap of the checkerboard assays represented the area under the growth curve (AUC, up to 16 h) of bacterial cells under the corresponding condition. The fractional inhibitory concentration index (FICI) was used to assess interactions between two drugs in combination. FICI ≤ 0.5 indicated synergy, whereas 0.5 < FICI ≤ 1 indicated an additive effect (details in **Methods**).

Together, these results suggested that combining colistin with inhibitors targeting OM repair, particularly lolamicin, represented a potential therapeutic strategy to effectively overcome clinically relevant colistin resistance.

## Discussions

Although colistin-mediated killing has long been considered independent of bacterial metabolic state^13,14^, we unexpectedly found that dissipating V_m_, a conserved physiological parameter linked to active bacterial metabolism, increased susceptibility to colistin. To investigate this phenotype, we adopted microfluidics, time-lapse microscopy and genetic screen to elucidate the poorly understood dynamics of colistin-triggered membrane disruption in living bacterial cells. Colistin rapidly disrupted the bacterial OM (**Fig. 6a**). In most cells, OM damage could not be repaired in time, resulting in progressively aggravated OM damage, followed by largely spontaneous IM disruption (**Supplementary Note 2**), leakage of cellular contents, and ultimately cell death (**Fig. 6b**). However, in a Vₘ-dependent manner, a subpopulation maintained a sufficiently high rate of OM precursor biosynthesis, and promptly replenished LPS and key structural lipoprotein components, thereby repairing otherwise lethal OM disruption (**Fig. 6c**). Guided by this mechanism, we showed that depolarizing Vₘ with CCCP or chemically disrupting the supply or transport of OM repair precursors using clinically relevant drugs, enhanced the eradication of this phenotypically tolerant subpopulation and thereby boosted colistin efficacy (**Fig. 6d**). These findings suggest that bacterial subpopulations with more active metabolism, and consequently more polarized IM and greater OM repair capacity, show unexpectedly enhanced resilience to polymyxin eradication. This reveals a noncanonical form of phenotypical drug tolerance sustained by metabolic activity and V_m_ that are inherently heterogeneous^27,28,30,32^ at single cell level.

**Fig. 6.**
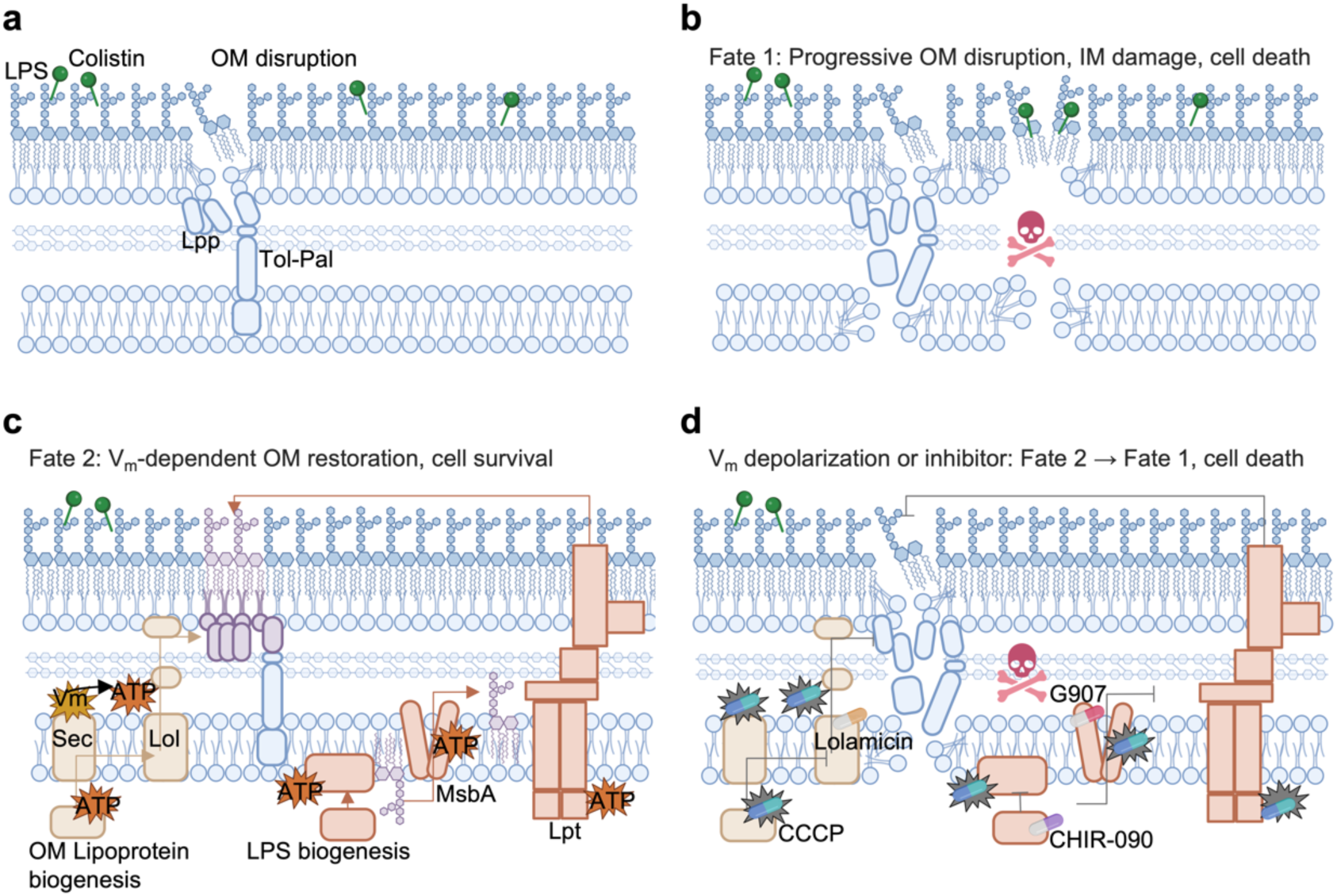
Proposed mechanistic model of phenotypical resilience upon colistin treatment mediated by V_m_-dependent OM repair. **a,** Colistin targeted OM and caused OM damage. **b,** Most bacteria failed to repair OM in time, or the rate of repair was lower than the rate of damage, leading to exacerbated OM damage. When OM damage became too severe, IM was subsequently damaged, cellular contents leaked out, and the cell ultimately died. **c,** A resilient subpopulation of bacteria survived through timely V_m_-dependent OM repair. **d,** Depolarizing the bacterial V_m_ or using inhibitors of key proteins involved in OM repair could impede the repair process, thereby killing those resilient cells and boosting the efficacy of colistin. The model was created with BioRender (https://biorender.com).

Borrelli et al. recently reported that polymyxin B lethality required an energy-dependent LPS supply to replenish its targets, and that CHIR-090 and G907 (LPS biogenesis inhibitors) antagonized polymyxin B activity, a finding that appeared to be contradictory to our results^21^. A key difference between the two studies is the extent of bacterial killing at the drug concentrations tested: a 1–2-log₁₀ reduction in viable counts in our study (**Fig. 1a, b, e and f**, **Fig. 3d–f**) compared with a 4–5-log₁₀ reduction in theirs. Notably, increasing the colistin concentration, and consequently reducing bacterial survival, shifted the effect of CHIR-090 and G907 from synergistic to merely non-synergistic but still addictive (**Extended Data Fig. 6a–f**). These findings suggest that the contribution of Vₘ-dependent LPS supply to polymyxin efficacy is multifaceted and thereby concentration-dependent. At lower polymyxin concentrations, OM repair may protect bacteria primarily by restoring membrane integrity; at higher concentrations, when available binding sites become limiting, continued LPS supply may instead promote killing by replenishing polymyxin targets. Consistent with this, administering LPS biogenesis inhibitors after high-dose colistin treatment still substantially reduced bacterial survival (**Extended Data Fig. 6g**), potentially via decoupling the inhibition of OM reconstruction from the depletion of available colistin-binding targets during colistin treatment. In contrast to LPS biogenesis inhibitors, lolamicin, which specifically inhibits OM lipoprotein translocation, exhibits more robust synergy with colistin across a range of colistin doses (**Extended Data Fig. 6c, f and Fig. 5d, h**).

Actually, limited exposure to unbound polymyxins at infection sites, such as in the lung infection with low drug accessibility, is frequently observed in vivo^22,23,33,34^ and may constrain bacterial killing at clinically achievable doses restricted by its toxicity^16,17^. To quantitatively model such limited killing in vivo, we here selected colistin concentrations that produced a 1–2-log₁₀ reduction in viable counts, a magnitude of killing typically observed in vivo^22,23,33,34^. These concentrations were 0.25 μg/mL for exponential-(**Fig. 1**) and 1.0–2.0 μg/mL for stationary phase *E.coli* (**Extended Data Fig. 6**), and were slightly below or within the reported plasma colistin concentration range of 0.5–4.0 μg/mL^16,49^. Under these conditions, inhibition of OM repair showed robust synergy with colistin, particularly when using lolamicin that specifically inhibited lipoprotein trafficking rather than LPS supply (**Figure 3d–f, and Extended Data Fig. 6a–f**). Our results support that OM repair inhibition as a potential translational strategy for enhancing polymyxin efficacy when limited exposure at infection site constrains bacterial killing, a common scenario in vivo^22,23,33,34^. Our findings further indicate that the extent of bacterial killing may complement plasma drug concentrations as a criterion for selecting in vitro conditions to model polymyxin treatment in vivo.

It is noted that previous studies have reported that CCCP potentiated colistin activity^50^. Here, using new experimental approaches to resolve poorly explored drug-triggered membrane damage dynamics, we revealed, for the first time, that this effect arose through the inhibition of Vₘ-dependent OM repair. Guided by these mechanistic insights, we identified recently discovered CHIR-090^42^, G907^43^, lolamicin^44^ and abaucin^45,46^ as potential clinically relevant colistin adjuvants with great translational promise, instead of highly toxic CCCP. Among these compounds, lolamicin and abaucin may be particularly promising (**Fig. 3d–f, Extended Data Fig. 6a–f, Fig. 5**), because they specifically inhibit OM lipoprotein transport without disrupting multifaceted LPS biosynthesis, thereby potentially impairing OM repair while preserving the supply of LPS that serve as polymyxin targets^21^ (**Supplementary Note 3**). Notably, targeting OM lipoprotein transport also substantially enhanced colistin-mediated killing in *K. pneumoniae* and *A. baumannii*, at concentrations near or well below the respective MICs of colistin and OM repair inhibitors (**Extended Data Fig. 7a-d**), suggesting a broad effective dosing range for combination therapy despite only mild activities of these inhibitors alone.

Vₘ has long been recognized as an important modulator of antibiotic killing^27–30,51,52^. However, previous studies have largely focused on antibiotics with cytoplasmic targets^27,28,30,51,52^, reflecting the localization of Vₘ across the cytoplasmic membrane and its potential role in drug influx^51,52^. A key conceptional advance of our study is the mechanistic demonstration how Vₘ unexpectedly modulates killing by polymyxins, which primarily target the cell envelope, particularly OM. These findings suggest that membrane potential could be leveraged to enhance the bactericidal activity of antibiotics with diverse modes of action. Nevertheless, the mechanisms governing bacterial Vₘ remain incompletely understood, and chemical tools for its manipulation are limited. This limitation is exemplified by our reliance on CCCP, a poorly selective and highly toxic compound, as the only widely recognized Vₘ-perturbing agent. Harnessing Vₘ to enhance antibiotic efficacy will therefore require systematic identification of conserved genetic determinants of its regulation, coupled with high-throughput screening for small molecules modulators.

## Methods

### Bacterial strains, plasmid construction, and cultivation conditions

All bacterial strains, plasmids, and primers used in this study are listed in **Supplementary Table 2, 3 and 4**. Unless otherwise specified, all experiments were performed using *Escherichia coli* K-12 BW25113. *K. pneumoniae* ATCC BAA-1144 and *A. baumannii* ATCC BAA-747 were also used in this study. *E. coli* K-12 BW25113 *attB*::*dCas9* was constructed by integrating the *dCas9* gene into the chromosomal *attB* site using a site-specific genomic integration method^53^. Expression of *dCas9* was tightly controlled by a Tet promoter inducible by anhydrotetracycline (aTc; Aladdin, A276282). The colistin-resistant strain *E. coli* K-12 BW25113 BasS R93P (CGC:CCC) was obtained through experimental evolution, as described below.

All plasmids were constructed using Gibson assembly, with *E. coli* DH5α used as the cloning strain. To construct pmod3_*tisB*, the *tisB* gene was amplified from the genome of *E. coli* K-12 BW25113 using 2 × Phanta Flash Master Mix (Vazyme, P510). The eViBac plasmid was derived from the previously described viBac plasmid^27^, with the membrane-targeting signal replaced by AcrZ to improve membrane localization. For the construction of pmod3_*dsbA*-*mScarlet*_*sfgfp*, *dsbA* and *sfgfp* were amplified from plasmids maintained in our laboratory (unpublished), whereas the *mScarlet-I3* coding sequence^54^ was synthesized by Tsingke Biotechnology (Beijing, China). For the construction of pmod3_*lpp*-*mScarlet*_*sfgfp*, the *lpp* gene was amplified from the genome of *E. coli* K-12 BW25113. For the construction of pmod3_*mcr-1*, the *mcr-1* gene (NCBI accession no. NG_050417.1) was synthesized by Tsingke Biotechnology.

Overnight seed cultures were prepared by inoculating single colonies from agar plates into Luria–Bertani (LB) medium containing 5 g/L yeast extract (Oxoid, LP0021B), 10 g/L tryptone (Oxoid, LP0042B), and 10 g/L NaCl (Macklin, S805275), followed by incubation for 12 h at 37 °C with shaking at 200 rpm. Cultures grown in a microplate reader (Tecan, Spark) were also incubated at 37 °C with shaking at 200 rpm. Ampicillin (100 μg/mL; Solarbio, A8180), kanamycin (50 μg/mL; Solarbio, K8020), or chloramphenicol (30 μg/mL; Solarbio, C8050) was used to maintain plasmids carrying the corresponding resistance markers. Expression from lac promoter-driven plasmids was induced with isopropyl β-D-1-thiogalactopyranoside (IPTG; Solarbio, I8070), whereas expression from pBAD promoter-driven plasmids was induced with L-arabinose (Solarbio, L8060).

### Survival assay

For survival assays with exponentially growing bacteria (*E.coli*, *K. pneumoniae* and *A. baumannii*), overnight seed cultures were diluted 1:350 into 700 μL of LB in 48-well plates. Growth was monitored by measuring OD_600_ every 5 min using a microplate reader. When the OD_600_ reached 0.2, 100 μL of culture (approximately 5 × 10⁶ cells) was transferred to LB to a final volume of 1 mL and exposed to the indicated antibiotic at 37 °C. Unless otherwise specified for time-course experiments, treatment lasted for 2 h. Cells were then collected by centrifugation at 6,000 × g for 5 min, the antibiotic-containing supernatant was discarded, and the pellet was resuspended in antibiotic-free LB. The suspension was serially diluted by tenfold for five times. A 5 μL aliquot of each dilution was spotted onto an LB agar plate. After the spots had been air-dried, plates were incubated overnight at 37 °C, and the resulting colonies were counted to determine the number of surviving bacteria. The theoretical detection limit was 200 CFU per 1 mL treatment sample, derived from plating 5 μL of the undiluted suspension. For survival assays with the TisB-overexpressing strain, ampicillin was used to maintain the plasmid, and TisB expression was induced with 0.5 mM IPTG. For assays with stationary-phase bacteria, a single colony was grown in LB for 18 h at 37 °C with shaking at 200 rpm. A 100 μL aliquot of this culture (approximately 1 × 10⁸ cells) was then transferred to LB to a final volume of 1 mL for antibiotic treatment at 37 °C.

The antibiotics and inhibitors used included ciprofloxacin (TargetMol, T8130), trimethoprim (TargetMol, T1153), sulfamethoxazole (Solarbio, S9641), rifampicin (TargetMol, T0681), gentamicin (TargetMol, T1326), ceftazidime (Solarbio, C9730), colistin (TargetMol, T1245), CCCP (Alfa Aesar, L06932.MC), CHIR-090 (Beyotime, SC3296), G907 (TargetMol, T11348), lolamicin (TargetMol, T88322), cerulenin (TargetMol, TQ0260), and abaucin (MCE, HY-18611A). The administered concentrations were provided in the corresponding experimental descriptions in the **Methods** and in the relevant figure captions.

### Flow cytometry sorting-based survival assay

Overnight seed cultures of cells carrying the eVibac V_m_ reporter were diluted 1:100 into M9 minimal medium supplemented with 4 g/L glucose (Absin, CAS 50-99-7) and 2 g/L casein hydrolysate (Aladdin, C304284). This medium was used to minimize interference with fluorescence detection. Cells were grown to OD_600_ of 0.2 and sorted according to their GFP/mScarlet-I3 fluorescence ratio using a Bigfoot cell sorter (Thermo Fisher). GFP fluorescence was measured with 488 nm excitation and a 507/19 nm emission filter; mScarlet-I3 fluorescence was measured with 561 nm excitation and a 615/24 nm emission filter. Sorting was performed with a 70 μm nozzle at approximately 2 × 10⁴ cells/s. For each condition, 1 × 10⁶ cells from the normal V_m_ or depolarized population were sorted into M9 minimal medium with supplement as shown above and containing ciprofloxacin (0.03 μg/mL) or colistin (0.04 μg/mL). The sorted cells were exposed to the antibiotic at 37 °C for 2 h. Because the initial cell number was low, lower antibiotic concentrations were used in this assay than in the bulk survival experiments as described above.

### Structured illumination microscopy (SIM)

High-resolution images of membrane localization were acquired using an ELYRA 7 microscope with Lattice SIM² (Zeiss, Germany), equipped with a Plan-Apochromat 63×/1.4 Oil DIC M27 objective and a PCO edge 4.2 sCMOS camera. The axial resolution was approximately 300 nm. Images were acquired with 488 nm and 561 nm excitation and reconstructed using the Lattice SIM² algorithm in ZEN 3.0 SR FP2 software.

### Inverted fluorescence microscopy

Except for SIM, mall other microscopy images were acquired using an IX73 inverted microscope equipped with an IX3-RFACA motorized fluorescence mirror turret (Olympus), a motrized XY stage (ProScan, H117P1XD), an X-Cite XYLIS LED light source, a temperature-controlled incubator (OKOLAB), 40× (NA 0.6) and 100× oil-immersion (NA 1.45) objectives, and a PRIME BSI EXPRESS camera. Green fluorescence was imaged using filters FF02-472/30, FF495-Di03, and FF02-525/40 (Semrock); red fluorescence using FF01-578/21, FF605-Di02, and FF01-623/32 (Semrock); and blue fluorescence using FF01-432/36, FF458-Di02, and FF01-474/27 (Semrock). Samples mounted on 1.5% agarose pads (Solarbio, A8350) were imaged with the 100× oil-immersion objective. For microfluidic experiments, cells were maintained at 37 °C, and phase-contrast and fluorescence images of the same field of view were acquired every 5 min using the 40× objective. Images were processed in Fiji (ImageJ, version 2.16.0)^55^. Displacement between successive frames was corrected using Linear Stack Alignment. Mother cells in the mother machine were identified and tracked using MicrobeJ (version 5.13p (1))^56^, which was also used to quantify changes in their fluorescence intensity. Cell identification and tracking results were then checked manually for errors.

### Microplate-based V_m_ measurements

To minimize interference from the growth medium with fluorescence measurements, bacterial cells were centrifuged at 6,000 × g for 5 min before the experiment. The LB supernatant was discarded, and the cells were resuspended in M9 minimal medium. Bacterial V_m_ responses were monitored using a microplate reader (Spark, Tecan) equipped with an automated liquid injector, which allowed CCCP to be added to depolarize bacterial cells during a specified cycle of kinetic acquisition (after the 10th cycle). Fluorescence was measured approximately every 2.5 min. Red fluorescence was measured using 580/20 nm excitation and 612/10 nm emission settings; green fluorescence was measured using 485/20 nm excitation and 520/10 nm emission settings.

### Membrane localization analysis

For V_m_ fluorescent probes with suboptimal IM localization, we quantified cellular localization using the spatial distribution of the fluorescence signal along the short axis of *E. coli* cells (**Extended Data Fig. 1d**). In wide-field microscopy images, IM-associated GFP fluorescence showed a broader spatial distribution than mScarlet-I3 fluorescence from cytoplasm. We therefore assessed membrane localization by comparing the corresponding widths of these two distributions. The equivalent width of each fluorescence profile was calculated as the integrated background-subtracted intensity divided by its maximum background-subtracted intensity:

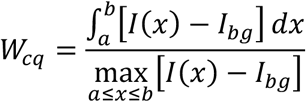

Here, I(x) is the fluorescence intensity at position x of the fluorescence profile along the short axis of the bacterial cells, I_bg_ is the background intensity, and [a, b] is the analyzed spatial interval. A larger W_cq_ indicates a broader fluorescence distribution.

For the Lpp OM localization assay, Overnight seed cultures of cells carrying the pmod3_lpp_mScarlet_sfgfp plasmid was diluted 1:100 into LB and grown at 37 °C with shaking at 200 rpm. Cells were grown to OD_600_ of 0.2 and expression was induced with 1 mM IPTG in the presence or absence of 20 μM CCCP. Samples were collected at 1 and 2 h after induction for microscopy. Lpp reporter exhibited clear OM localization, leading to strong peripheral and weak cytoplasmic fluorescence. Here, we used the peak-to-trough ratio of the spatial fluorescence profile along the short axis of bacterial cells to quantify cellular locations of nascent Lpp in the presence or absence of CCCP (**Extended Data Fig. 5d**):

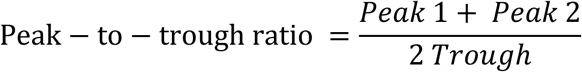

### MIC determination

To determine the MIC of an individual strain, an overnight culture derived from a single colony was diluted 1:350 into 700 µL of LB in a 48-well plate and grown in a microplate reader until the OD₆₀₀ reached 0.2. This culture was then used as the inoculum for MIC testing. Eight antibiotic concentrations were tested in a 96-well plate, comprising a 0 µg/mL control and seven concentrations in a twofold dilution series. Each well was inoculated with 1 × 10⁵ cells, and growth in LB was monitored in a microplate reader for at least 14 h. The lowest concentration that completely inhibited growth was defined as the MIC. For liquid cultures collected after antibiotic killing (**Extended Data Fig. 2c**), cells were allowed to recover in fresh LB for 3 h before 1 × 10⁵ cells were taken for MIC determination using the same procedure.

### Design and fabrication of microfluidic devices

Based on a previously reported design^35,36^, a customized mother machine microfluidic device was designed with growth channels of seven different widths: 1.0, 1.2, 1.4, 1.6, 1.8, 2.0, and 2.2 μm. Channels with widths of 1.2, 1.4, and 1.6 μm were primarily used in this study to accommodate differences in cell widths among the bacterial strains investigated here. All cell-trapping channels were 25 μm long and 1.8 μm high, whereas the main flow channel was 30 μm high. Photomasks and silicon-wafer master mold were custom-designed and fabricated by micro resist technology (Germany).

Polydimethylsiloxane (PDMS) devices were fabricated by soft lithography using SYLGARD 184 (Dow). The elastomer base and curing agent were thoroughly mixed at a ratio of 10:1 (w/w), degassed under vacuum, and poured onto the wafer molds. The PDMS was cured at 65 °C for 6 h, peeled off the molds, and cut into individual devices. Residual dust was removed from the PDMS surfaces using adhesive tape (3M). The PDMS devices were then bonded to D 263 T glass substrates (SCHOTT) following surface activation using a vacuum plasma treatment system (PTL-VM500, Putele, Zhaoyuan, China). The bonded devices were subsequently baked at 95 °C for 3 h to strengthen the PDMS–glass bond and were prepared at least one day before use. Before each experiment, the microchannels were incubated with 1% (w/v) bovine serum albumin (BSA; Absin, abs915) at 37 °C for 1 h to minimize nonspecific adhesion of *E. coli* to the channel surfaces and prevent channel clogging.

### Single-cell analysis of membrane damage kinetics

An overnight culture of *E. coli* K-12 BW25113 carrying the pmod_*dsbA*-*mScarlet*_*sfgfp* plasmid was diluted 1:100 into fresh LB supplemented with ampicillin and grown at 37 °C with shaking at 200 rpm to an OD_600_ of 0.2. Cells were harvested by centrifugation at 4,000 rpm for 5 min and resuspended to obtain a 100-fold-concentrated cell suspension. The suspension was introduced into the microfluidic device using a syringe, and the device was maintained at 37 °C for approximately 20 min to allow cells to enter the growth channels. Cells remaining in the main channel were then flushed out. The device was connected to a multichannel pressure controller (FluidicLab, Shanghai, China), operated at a driving pressure of 500 mbar, and mounted on a fluorescence microscope for imaging. Switching between drug-containing and drug-free media was achieved within 1 min by opening and closing the fluid-switching channels of the device. Loss of mScarlet-I3 fluorescence was used as an indicator of OM damage, whereas loss of sfGFP fluorescence was used as an indicator of IM damage. Fluorescence images of both mScarlet-I3 and sfGFP were acquired with an exposure time of 300 ms. IM permeabilization and cell death were further assessed using 0.5 μM SYTOX Blue (Invitrogen, S11348). Because SYTOX Blue fluorescence could also be detected using the filter set employed for sfGFP imaging (FF02-472/30, FF495-Di03, and FF02-525/40), SYTOX Blue staining was performed only at the end of each experiment to avoid interference with sfGFP measurements. Cells were stained for 5 min and subsequently imaged using phase-contrast microscopy and the blue fluorescence channel.

### Construction of sgRNA libraries

A genome-wide sgRNA library targeting *E. coli* K-12 BW25113 was designed based on a previously published study^37,53^. Those sgRNAs containing previously reported bad-seed sequences were excluded^53^, and the number of sgRNAs per gene was reduced from 15 to 5 to increase library coverage during screening and reduce experimental complexity. To maximize gene knockdown efficiency, sgRNAs targeting the non-template strand near the 5′ end of each gene were preferentially selected^37^. In addition, 366 non-targeting sgRNAs were included as negative controls. The resulting library comprised 20,726 sgRNAs, including sgRNAs targeting 4,147 genes and the non-targeting controls (**Supplementary Data 1**). The corresponding oligonucleotide pool was synthesized by Twist Bioscience (South San Francisco, CA, USA).

Strong knockdown of essential genes^57^ can substantially impair cellular fitness, resulting in sgRNA depletion early in the screening, before drug administration. Such depletion can compromise the reliable assessment of the contribution of essential genes to colistin tolerance. A previously reported approach uses single-nucleotide mismatches to attenuate sgRNA-mediated gene knockdown, with mismatch position, mismatch identity, and GC content jointly determining the knockdown efficiency for essential genes^38^. Based on this approach, we designed up to 18 single-nucleotide-mismatched sgRNAs for each of 313 essential genes. The predicted relative knockdown efficiencies were distributed approximately evenly across a range extending from below 0.1 to above 0.9. This library comprised 5,447 sgRNAs (**Supplementary Data 2**). The effects of sgRNA-mediated knockdown were experimentally assessed using cellular growth as a proxy for knockdown activity (**Supplementary Fig. 2a**). Those sgRNAs with negligible or excessively strong effects similar to perfectly matched counterparts were excluded from downstream analyses. In particular, we selected sgRNAs with experimentally determined fitness values between −2.5 and −0.5, defined as the log_2_ fold change relative to non-targeting sgRNAs. Selection was performed using the combined set of fully matched and single-nucleotide-mismatched sgRNAs targeting each essential gene. At least 5 sgRNAs were retained per gene, except for a small subset of genes for which at least 3 sgRNAs were retained (**Supplementary Data 3**).

The synthesized oligonucleotide pools were PCR amplified in 20 μL reactions containing 10 ng of template DNA, 0.6 μL of each primer (10 μM), and 10 μL of 2× KAPA HiFi HotStart ReadyMix (Roche, 07958935001). The cycling conditions were as follows: 98 °C for 45 s; 6 cycles (98 °C, 15 s; 62 °C, 30 s; 72 °C, 30 s); and 72 °C for 1 min. The amplified products were purified using VAHTS DNA Clean Beads (Vazyme, N411) and cloned into the pTargetF plasmid using Golden Gate assembly. Each 15 μL assembly reaction contained 40 ng of plasmid backbone, 40 ng of amplified oligonucleotide pool, 600 U of T4 DNA ligase (NEB, M0202L), 18 U of BsaI-HFv2 (NEB, R3733L), and 1.5 μL of 10× T4 DNA ligase buffer. The assembly conditions were as follows: 30 cycles (37 °C, 5 min; 16 °C, 5 min), followed by 60 °C for 5 min. The assembly products were immediately transformed into 150 μL of chemically competent *E. coli* DH10B cells by heat shock. Following recovery in SOC medium (Solarbio, LA2500) for 1 h, cells were plated on LB agar plates. Each transformation yielded approximately 4 × 10⁵ colonies. Multiple independent assembly and transformation reactions were performed, and the resulting colonies were pooled to achieve an overall coverage exceeding 200-fold for each library. All colonies were scraped from the plates and pooled for plasmid extraction. NGS analysis of the resulting plasmid libraries confirmed high sgRNA sequence fidelity and uniform sgRNA representation. Electrocompetent cells of *E. coli* K-12 BW25113 *attB*::*dCas9* were prepared. To minimize the occurrence of co-transformants carrying multiple library plasmids, 30 pg of library plasmid DNA was added to each 50 μL aliquot of electrocompetent cells. Following electroporation, cells were recovered in SOC medium for 1 h and plated on LB agar plates. Each electroporation yielded approximately 5 × 10⁵ colonies. Multiple independent electroporation reactions were performed, and the resulting colonies were pooled to achieve an overall coverage exceeding 200-fold for each library. All colonies were scraped from the plates and pooled. The pooled cells were supplemented with glycerol to a final concentration of 25% (v/v), snap-frozen in liquid nitrogen, and stored at −80 °C for subsequent experiments. The genome-wide sgRNA library and the essential gene mismatch library were stored separately. Plasmid DNA was also extracted from aliquots of the pooled cells, and NGS analysis confirmed uniform sgRNA representation.

### CRISPRi screening under drug treatment

sgRNAs were constitutively expressed from the pTargetF plasmid, whereas genomically integrated dCas9 was induced with 200 nM aTc. To maintain adequate representation of sgRNAs targeting essential genes before drug treatment, the growth rates of the two libraries were assessed before screening. The growth rate of the essential gene mismatch library was approximately 70% of that of the genome-wide library. Considering library size, growth rate, and the aim of retaining information on essential genes whose knockdown substantially affects fitness before colistin treatment, the initial inocula were set at 8 × 10⁶ cells for the genome-wide library and 4 × 10⁶ cells for the essential gene mismatch library. Each library was cultured in a volume of 100 mL at 37 °C with shaking at 200 rpm, with aTc added at the start of cultivation. After 9 generations of growth, the cultures were treated with colistin (0.25 µg/mL), in the presence or absence of CCCP (50 µM) for 2 h. All cells were then harvested by centrifugation at 4,000 rpm for 10 min, and plasmid DNA was extracted.

NGS libraries were prepared from the purified plasmid DNA using KAPA HiFi HotStart ReadyMix for all PCR amplification steps. First, the 20-nt sgRNA variable region (N20) was amplified using specific primers. Each 50 μL PCR contained 40 ng of plasmid DNA and 5 μL of each primer (10 μM). The cycling conditions were as follows: 98 °C for 45 s; 8 cycles (98 °C, 15 s; 60 °C, 30 s; 72 °C, 30 s); and 72 °C for 1 min. The PCR products were purified using VAHTS DNA Clean Beads, and the entire purified product was used as the template for a second PCR to incorporate Illumina sequencing adapters using P5 and P7 primers carrying sample-specific indexes. The same cycling conditions were used, except that the number of amplification cycles was reduced to 6. The resulting products were purified using magnetic beads and quantified using a Qubit 4 Fluorometer (Invitrogen). Sequencing was performed by LC-Bio (Hangzhou, China) on an Illumina NovaSeq platform with paired-end 150-bp reads. Data analysis comprised three steps: read mapping and sgRNA counting, sgRNA fitness calculation, and gene fitness calculation. All analyses were performed using a custom analysis pipeline^37^.

### Recovery on agar plates containing inhibitors after drug treatment

Under the conditions used in this study, cells treated with colistin (0.25 µg/mL) for 1 h appeared to be at a stage of maximal damage before the onset of repair (**Fig. 1f**). Log-phase and stationary-phase cells were treated with 0.25 and 2 μg/mL colistin, respectively, for 1 h. Following treatment, cells were harvested by centrifugation at 6,000 × g for 5 min to discard colistin-containing supernatants, resuspended in antibiotic-free LB medium, and plated on LB agar containing various low concentrations of inhibitors. Cells not treated with colistin were used as controls. As in the survival assay, the detection limit was 200 viable bacteria cells.

### Evolution of colistin-resistant strains and genome resequencing

Wild-type *E. coli* K-12 BW25113 from an overnight seed culture was inoculated into a 96-well plate at an initial inoculum of 10⁵ cells per well and cultured in the presence of a high concentration of colistin (3 μg/mL). Although this concentration completely inhibited wild-type growth, growth was observed in individual wells after more than 6 h, potentially reflecting a growth advantage conferred by resistance mutations. Bacteria from these wells were isolated, and their colistin MIC was determined to be 32 μg/mL, substantially higher than that of the wild type (0.2 μg/mL).

To identify mutations potentially responsible for colistin resistance, genomic DNA was extracted using a bacterial genomic DNA extraction kit (TIANGEN, DP302), and paired-end sequencing libraries were prepared using a Tn5-based library preparation method. Robust Tn5 Transposase (Robustnique Corporation Ltd., Tianjin, China) was assembled with oligonucleotides into transposome complexes for genomic DNA fragmentation according to the manufacturer’s instructions. Each 20 μL fragmentation reaction contained 12 ng of genomic DNA, 0.15 U of Tn5 transposase, and 4 μL of 5× LM buffer. The reaction was incubated at 55 °C for 10 min, after which 5 μL of 5× TS buffer (Vazyme, TD511) was immediately added and gently mixed to terminate the reaction. The expected fragment size range was 250–600 bp. The entire reaction mixture was then used as the template for a 50 μL PCR (Vazyme, TD511) with sample-specific P5 and P7 primers to incorporate Illumina sequencing adapters. The cycling conditions were as follows: 72 °C for 3 min; 8 cycles (98 °C, 30 s; 60 °C, 30 s; 72 °C, 3 min); and 72 °C for 5 min. The PCR products were purified using magnetic beads and quantified using a Qubit 4 Fluorometer. Sequencing was performed by LC-Bio on an Illumina NovaSeq platform with paired-end 150-bp reads. Sequencing reads were aligned to the reference genome (NC_000913.3), and mutations were identified using breseq (version 0.35.3)^58^ with default parameters. Regions containing the identified mutations were subsequently amplified using specific primers, and the mutations were further validated by Sanger sequencing (Tsingke Biotechnology).

### Checkerboard assay

Checkerboard assays were performed in 96-well plates to assess potential synergistic interactions between two drugs. Eight concentrations were selected for each drug based on its MIC, comprising a drug-free condition (0 μg/mL) and seven concentrations increasing in twofold increments. Colistin concentrations increased along the horizontal axis, whereas concentrations of the other drug increased along the vertical axis. Each well contained a total culture volume of 200 μL with an initial inoculum of 10⁵ cells. Growth curves were recorded for at least 16 h using a microplate reader, and the area under the growth curve (AUC) was used to quantify growth inhibition. The MIC was defined as the lowest drug concentration that completely inhibited bacterial growth. The fractional inhibitory concentration index (FICI) was used to assess interactions between the two drugs and was calculated as follows:

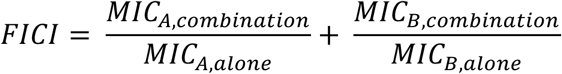

Here, MIC in combination and MIC alone denote the MIC of each drug when used in combination and alone, respectively. Drug interactions were classified as synergistic (FICI ≤ 0.5), additive (0.5 < FICI ≤ 1), indifferent (1 < FICI ≤ 4), or antagonistic (FICI > 4).

### Statistics and reproducibility

The statistical tests, significance levels, and sample sizes for all analyses in this study are indicated in the figures or figure legends. Exact P values are provided in the source data files. Most statistical analyses were performed using GraphPad Prism 10. Statistical tests included t-tests, the Mann–Whitney test, one-way ANOVA, Brown–Forsythe and Welch ANOVA, the Kruskal–Wallis test, and two-way repeated-measures ANOVA. Tukey’s, Dunnett’s, Dunnett’s T3, or Dunn’s multiple-comparisons tests were applied where appropriate. NGS data analyses were performed using Python 2.7.18, with two-sided unpaired t-tests followed by Storey–Tibshirani correction for multiple testing.

## Data availability

Raw NGS data from the CRISPRi screen under drug treatment will be deposited in the NCBI Sequence Read Archive (SRA). All other data and materials related to this work are available from the corresponding author upon reasonable request.

## Code availability

All NGS data analyses were performed using a previously published custom analysis pipeline^37^. No new analysis code was developed in this study.

## Acknowledgements

We thank D. Du from ShanghaiTech University (currently at Zhengzhou University) for advice on the design of the membrane potential probe; H. Zhu from ShanghaiTech University for kindly providing knockout strains; S. Zhao from ShanghaiTech University for critical discussion of the manuscript; Y. Xiong from the Molecular and Cell Biology Core Facility, School of Life Science and Technology, ShanghaiTech University, for assistance with flow cytometric sorting; and X. Li and Z. Yang from the Molecular Imaging Core Facility, School of Life Science and Technology, ShanghaiTech University, for assistance with SIM; and X. Liu and J. Wang from the Biophysics Core Facility, School of Life Science and Technology, ShanghaiTech University, for assistance with BSL-2 laboratory. This work was supported by the National Natural Science Foundation of China (32570105 to T.W.), the Natural Science Foundation of Shanghai (25ZR1402369 to T.W.), DFYCQN program of Shanghai (2026DFYCQN01 to T.W.), and the startup grant from ShanghaiTech University (to T.W.).

## Author contributions

Q.T. and T.W. designed the research. Q.T. and T.Y. performed the experiments. Q.T. and T.W. analyzed the data. K.X. provided critical input on the project design. X.X. contributed to sensor construction. Q.T. and T.W. wrote and revised the manuscript. T.W. supervised the project. All authors discussed and edited the manuscript.

## Extended Data figures and Captions

**Extended Data Fig. 1.**
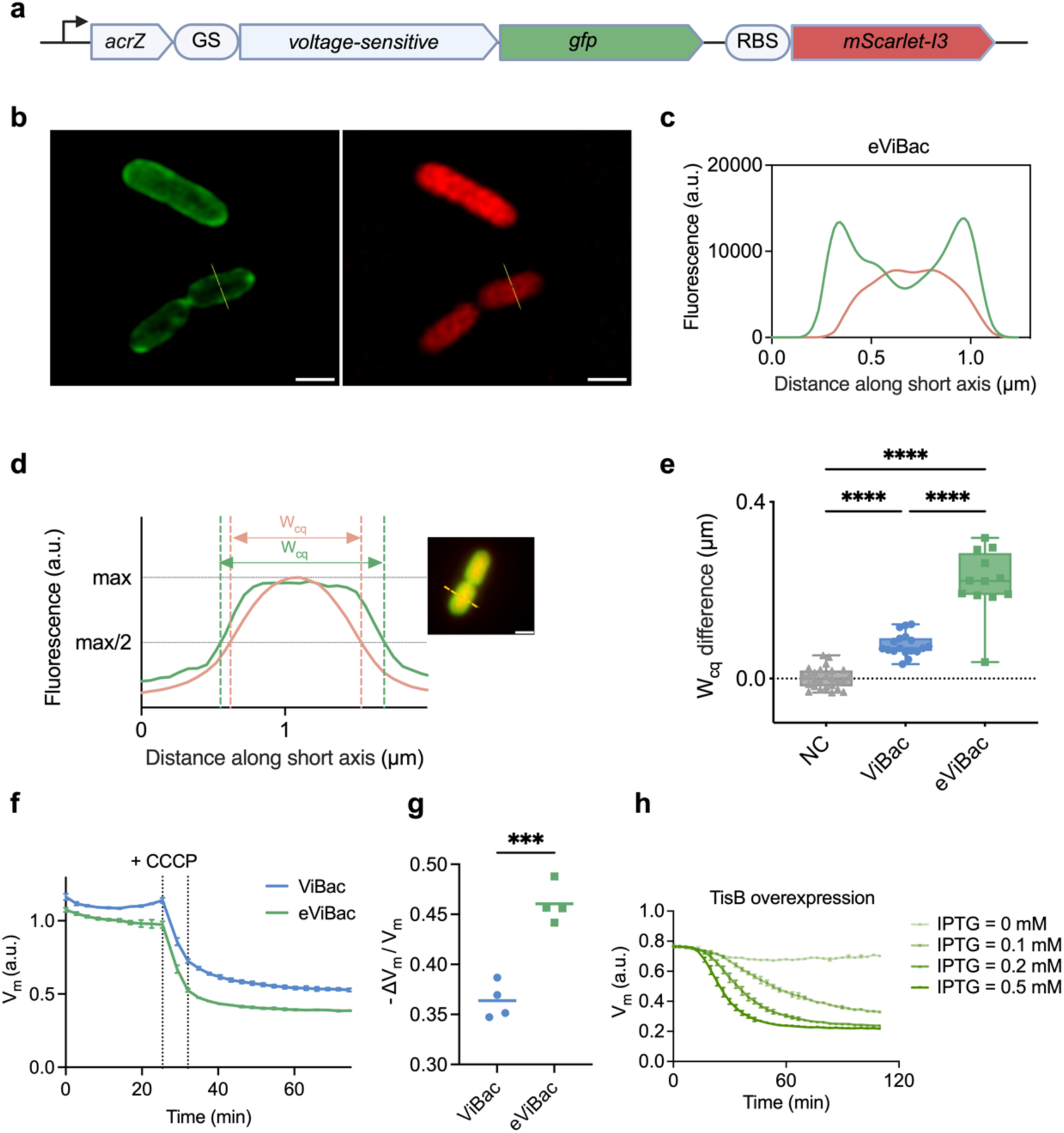
Characterization of the optimized V_m_ probe eViBac, which showed improved membrane localization and thereby more sensitive response to V_m_ change. **a,** Molecular design of eViBac. AcrZ is a single-pass transmembrane protein with its N terminus located in the periplasm. The voltage-sensing domain is derived from a voltage-sensitive phosphatase^27^. AcrZ and the membrane voltage-sensing domain were connected by a flexible Gly-Ser linker. Upon V_m_ depolarization, GFP fluorescence signal decreases. mScarlet-I3 was used to normalize protein expression among individual cells and was encoded in the same transcriptional unit but translated separately. **b, c,** Membrane localization of eViBac characterized by structured illumination microscopy (SIM). GFP localized to the cell membrane, whereas mScarlet-I3 localized to the cytoplasm. **d, e,** Quantification of membrane localization of original and improved V_m_ sensors. Under an inverted fluorescence microscope, the difference in corresponding widths between GFP and mScarlet-I3 fluorescence intensity was used to quantify the degree of membrane localization (see **Methods**). NC lacked a membrane localization signal (n = 26), ViBac (n = 18), and eViBac (n = 12). **f,** Depolarization responses of different V_m_ probes after addition of 50 μM CCCP. The two vertical dashed lines indicate the time interval immediately after CCCP shock used to calculate sensor response in **g** (n = 4), quantification of V_m_ changes within the first 7 min after CCCP shock. **h,** V_m_ depolarization under different levels of TisB overexpression (n = 2). **b, d,** Scale bars, 1 μm. For **f–h,** at least two independent biological replicates were performed. Data were presented as the mean ± SD. For **e**, Brown–Forsythe and Welch ANOVA test was used, followed by Dunnett’s T3 multiple comparisons test; for **g**, a two-tailed unpaired t-test was used. *** *p* < 0.001; **** *p* < 0.0001.

**Extended Data Fig. 2.**
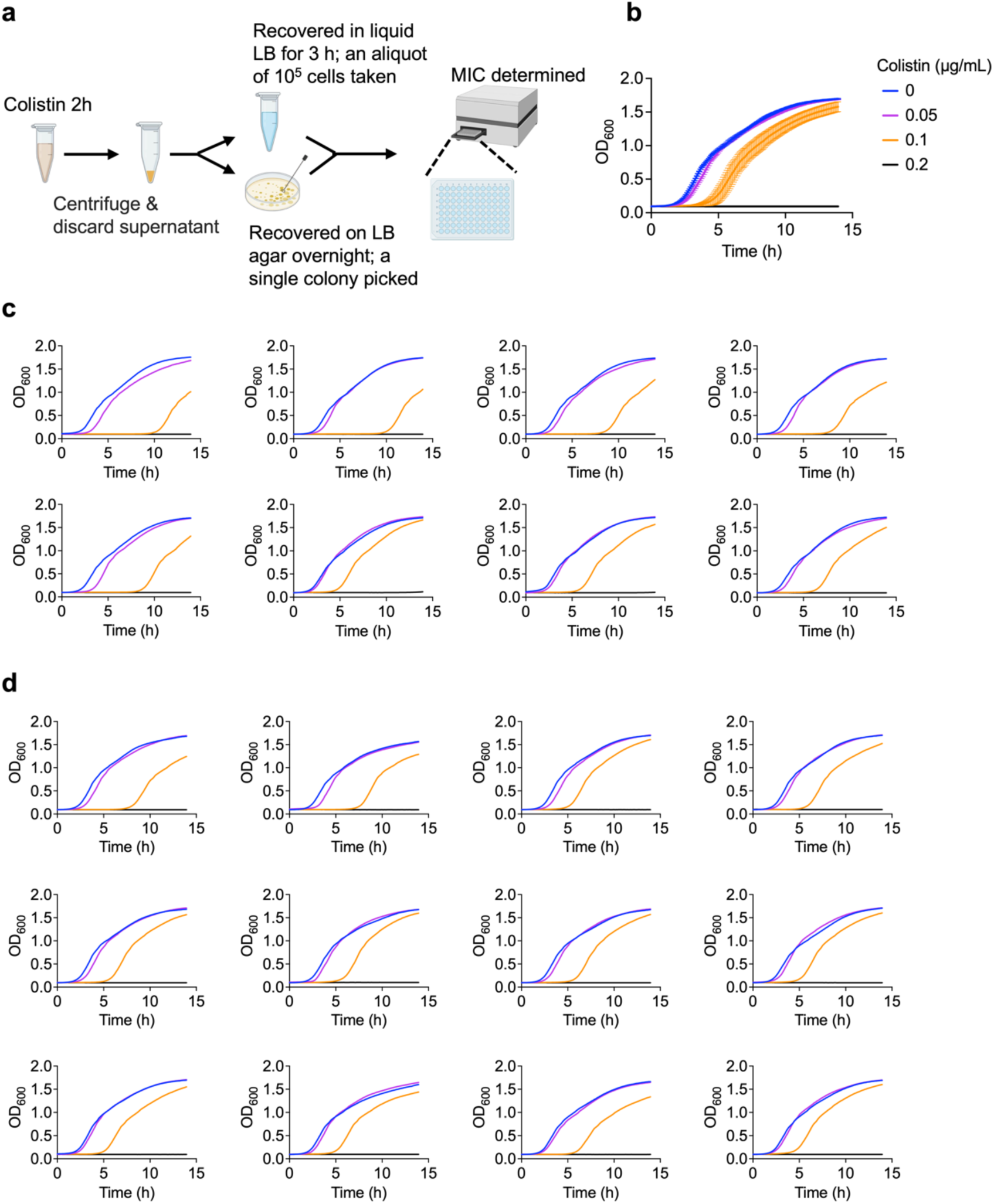
Cells that were resilient after colistin treatment were not resistant mutants. **a,** Experimental workflow. Cells were treated with 0.25 µg/mL colistin for 2 h, after which colistin was removed by centrifugation. Two approaches were used to determine whether the resilient cells were resistant mutants. In method 1, colistin-treated cells were allowed to recover in antibiotic-free liquid LB medium for 3 h. In method 2, treated cells were plated on antibiotic-free solid LB medium and allowed to recover overnight; individual colonies were picked and cultured the next day. For both methods, the colistin minimum inhibitory concentration (MIC) was determined by measuring the growth of 10⁵ cells across a range of colistin concentrations. The workflow in panel **a** was created with BioRender (https://biorender.com). **b,** Colistin MIC of the wild-type *E. coli* strain, determined using 10⁵ cells. The MIC was 0.2 µg/mL. Data are mean ± SD from three independent biological replicates. **c,** Colistin MIC of cells collected after 2 h of treatment in the experiment shown in Fig. 1f, determined using method 1. Each panel represented an independent biological replicate (n = 8). The MIC was 0.2 µg/mL in all eight replicates, identical to that of the wild-type strain. **d,** Colistin MIC of individual colonies obtained using method 2. Each panel represented one colony (n = 12). The MIC was 0.2 µg/mL for all twelve colonies, identical to that of the wild-type strain.

**Extended Data Fig. 3.**
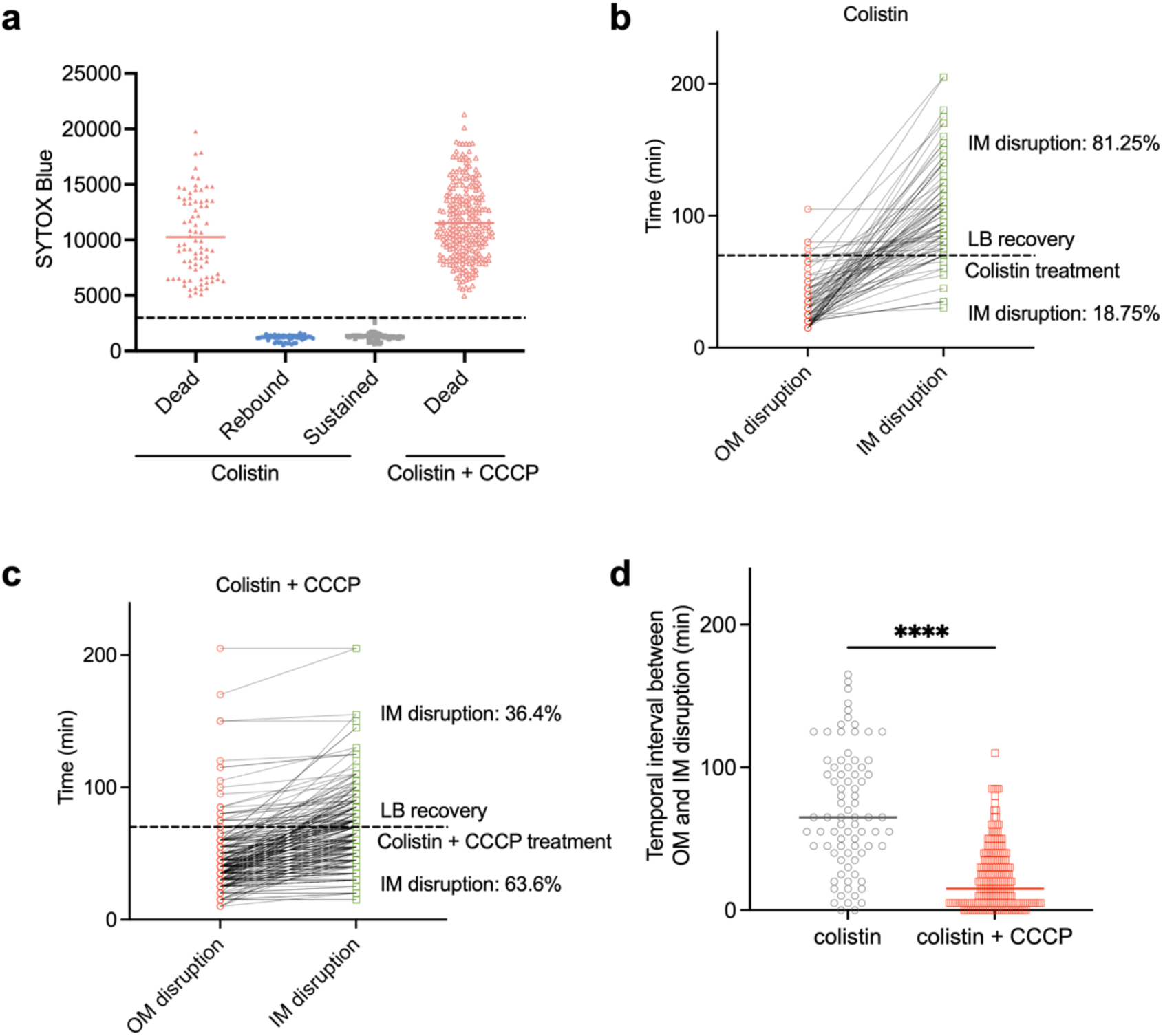
V_m_ depolarization shortened the interval between OM disruption and IM disruption as well as cell death. **a,** At the end of the experiment, cell viability was determined by SYTOX Blue staining. The SYTOX Blue fluorescence intensities of cells with different fates were shown; the dashed line indicated the threshold used to defined positive cells as dead cells (**Supplementary** Figure 1e). Temporal distributions of the onset of complete OM disruption and the corresponding onset of IM disruption, following treatment with colistin alone shown in panel **b,** and the group treated with colistin and CCCP shown in panel **c.** For **b** and **c**, the horizontal dashed line indicated the timing of drug removal. **d,** Temporal intervals between the onset of complete OM damage and that of IM disruption, calculated from **b** and **c**; two-tailed Mann–Whitney test was used; **** *p* < 0.0001.

**Extended Data Fig. 4.**
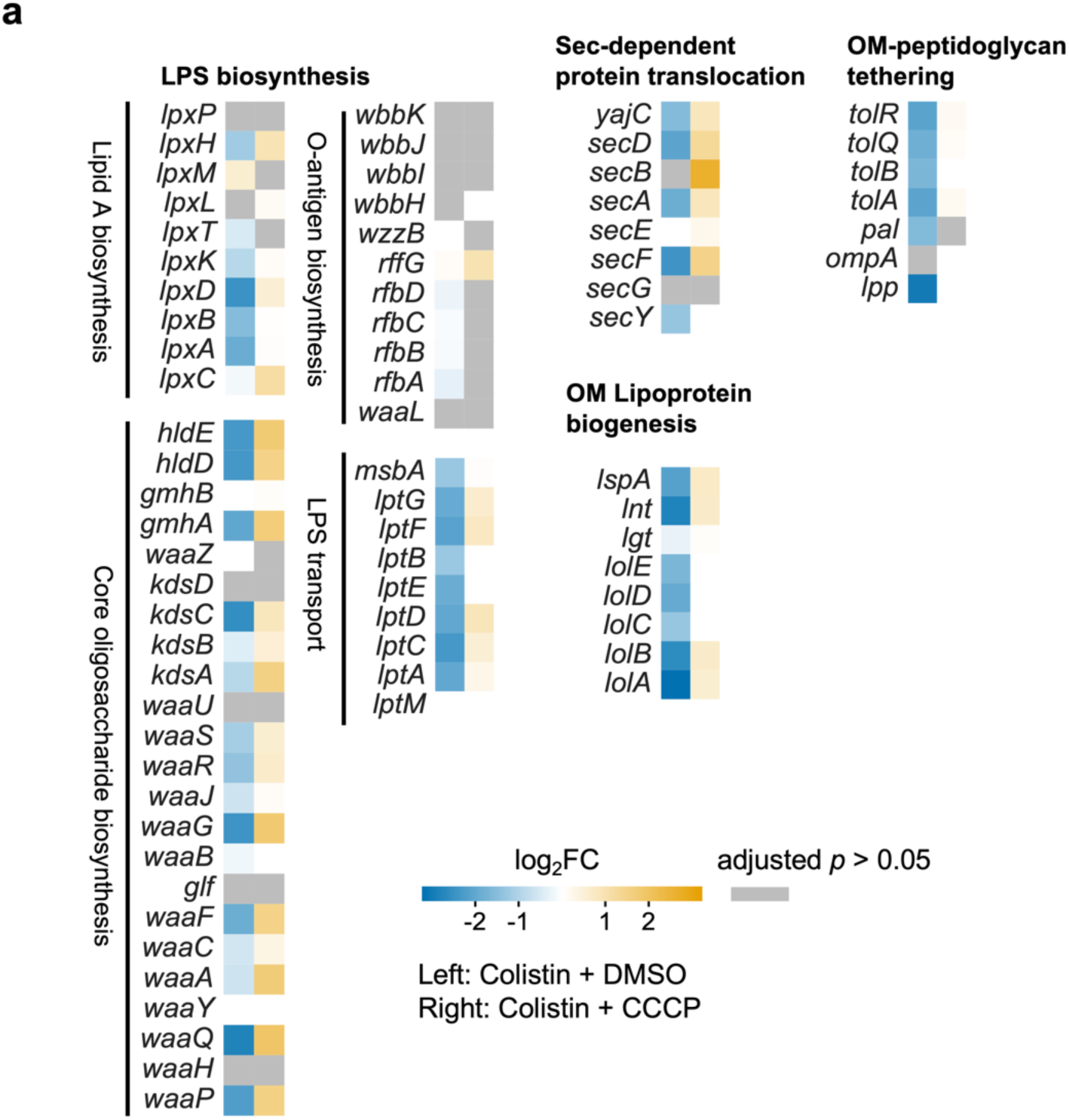
Detailed genetic screen results for OM-repair-related pathways, corresponding to Fig. 3b, c. **a,** Detailed results about those OM-repair-related pathways from the genetic screen. For each pathway, the left and right columns showed the results for the colistin-treated group and the colistin plus CCCP-treated group, respectively.

**Extended Data Fig. 5.**
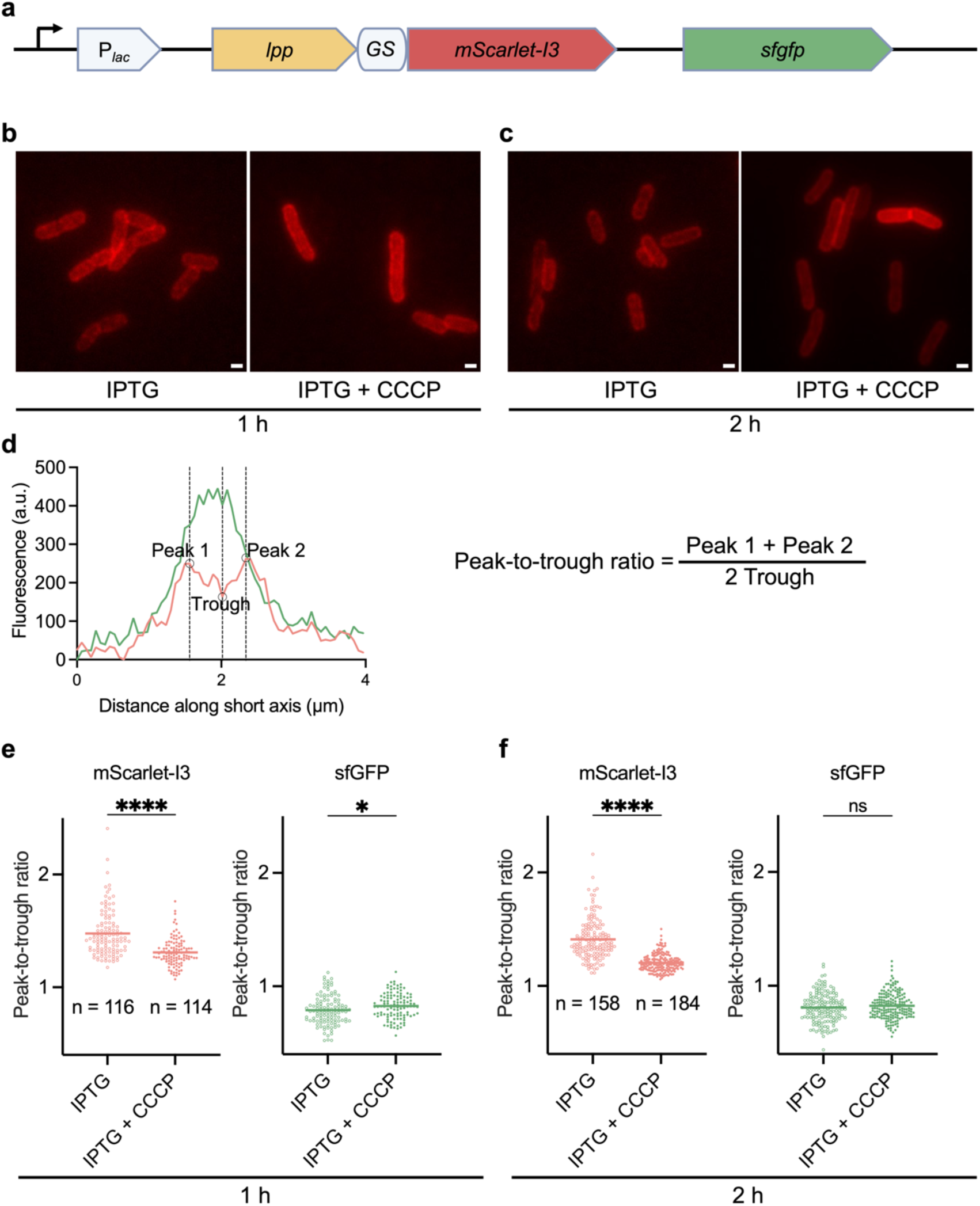
*lpp–mScarlet-I3* fusion reporter demonstrated that OM lipoprotein transport depended on V_m_. **a,** Molecular design of the *lpp–mScarlet-I3* fusion reporter. The *lac* promoter drove IPTG-induced expression, and Lpp was fused to mScarlet-I3 via a flexible Gly-Ser linker. Note that Lpp was a key OM component, responsible to anchoring OM to cell wall; *lpp* knockdown led to substantial fitness defect upon colistin treatment, while CCCP treatment rescued such defect (**Extended Data** Fig. 4). mScarlet-I3 reported the localization of Lpp, whereas cytoplasmic sfGFP served as a control. **b, c,** Representative fluorescence microscopy images showing the membrane and cytoplasmic distribution of the Lpp–mScarlet-I3 in cells induced in the absence or presence of CCCP (20 μM) for 1 h **(b)** or 2 h **(c)**. **d,** Schematic illustrating the quantification of cellular Lpp distribution. Fluorescence intensity profiles were plotted along the short axis of each cell. The two mScarlet-I3 fluorescence peaks, corresponding to Lpp localization at the OM, were identified, and their mean intensity was divided by the intensity at the trough between them. The resulting ratio measured the cellular distribution of Lpp: values greater than 1 indicated OM localization, with higher values indicating more pronounced OM localization. The same ratio was calculated for cytoplasmic sfGFP using the same positions along the short axis as a control. Notably, unlike in **Extended Data** Fig. 1d, e, clear membrane localization was observed here even in the presence of CCCP, making corresponding widths analysis unsuitable. **e, f,** Quantification of intracellular Lpp distribution under the indicated treatments after 1 h **(e)** or 2 h **(f)** of induction, using the method illustrated in panel **d**. **b, c,** Scale bars, 1 μm. For **e, f,** two-tailed Mann–Whitney tests were used; * *p* < 0.05; **** *p* < 0.0001; ns, not significant.

**Extended Data Fig. 6.**
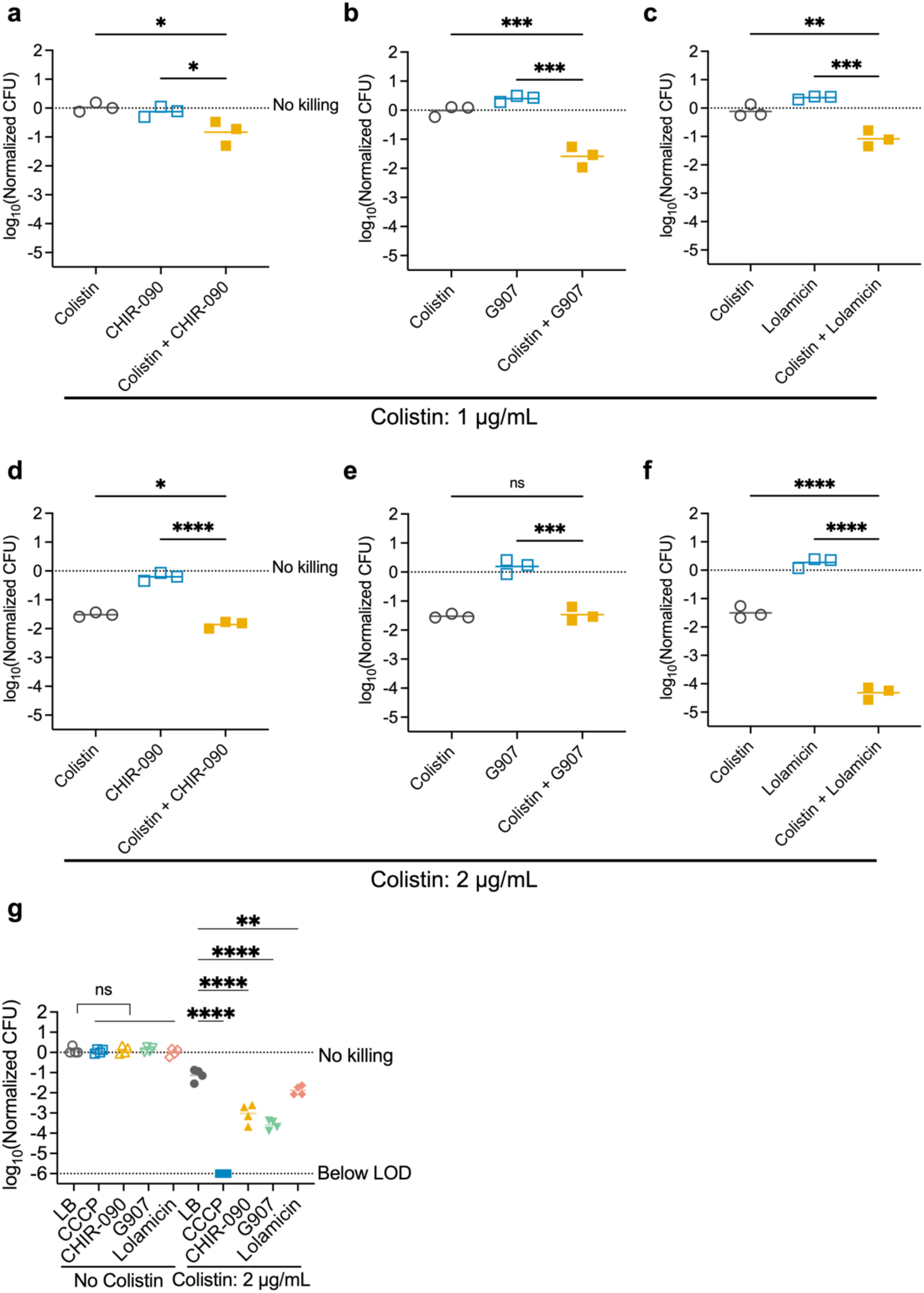
The enhancement of colistin efficacy by inhibition of OM repair was conserved in stationary-phase cells at a higher bacterial cell density. **a– c,** Survival was assessed for stationary-phase bacteria after 2 h of combined treatment with 1 µg/mL colistin and **a,** CHIR-090 (0.125 µg/mL); **b,** G907 (8 µg/mL); **c,** lolamicin (0.25 µg/mL). **d–f,** Survival was assessed for stationary-phase bacteria after 2 h of combined treatment with 2 µg/mL colistin and **d,** CHIR-090 (0.125 µg/mL); **e,** G907 (8 µg/mL); **f,** lolamicin (0.25 µg/mL). **g,** Using the experimental procedure shown in Fig. 4a, stationary-phase *E. coli* cells were treated with 2 µg/mL colistin for 1 h. Colistin was then removed by centrifugation, and the cells were plated on LB agar containing inhibitors at concentrations that did not affect normal bacterial growth. Survival was then determined. All experiments in **a–g** used stationary-phase bacteria that had been cultured overnight for 18 h. For **a–f**, three independent biological replicates were performed, and one-way ANOVA followed by Tukey’s multiple comparisons test was used. For **g**, four independent biological replicates were performed, and one-way ANOVA followed by Dunnett’s multiple comparisons test was used. \**p* < 0.05; ** *p* < 0.01; *** *p* < 0.001; **** *p* < 0.0001; ns, not significant.

**Extended Data Fig. 7.**
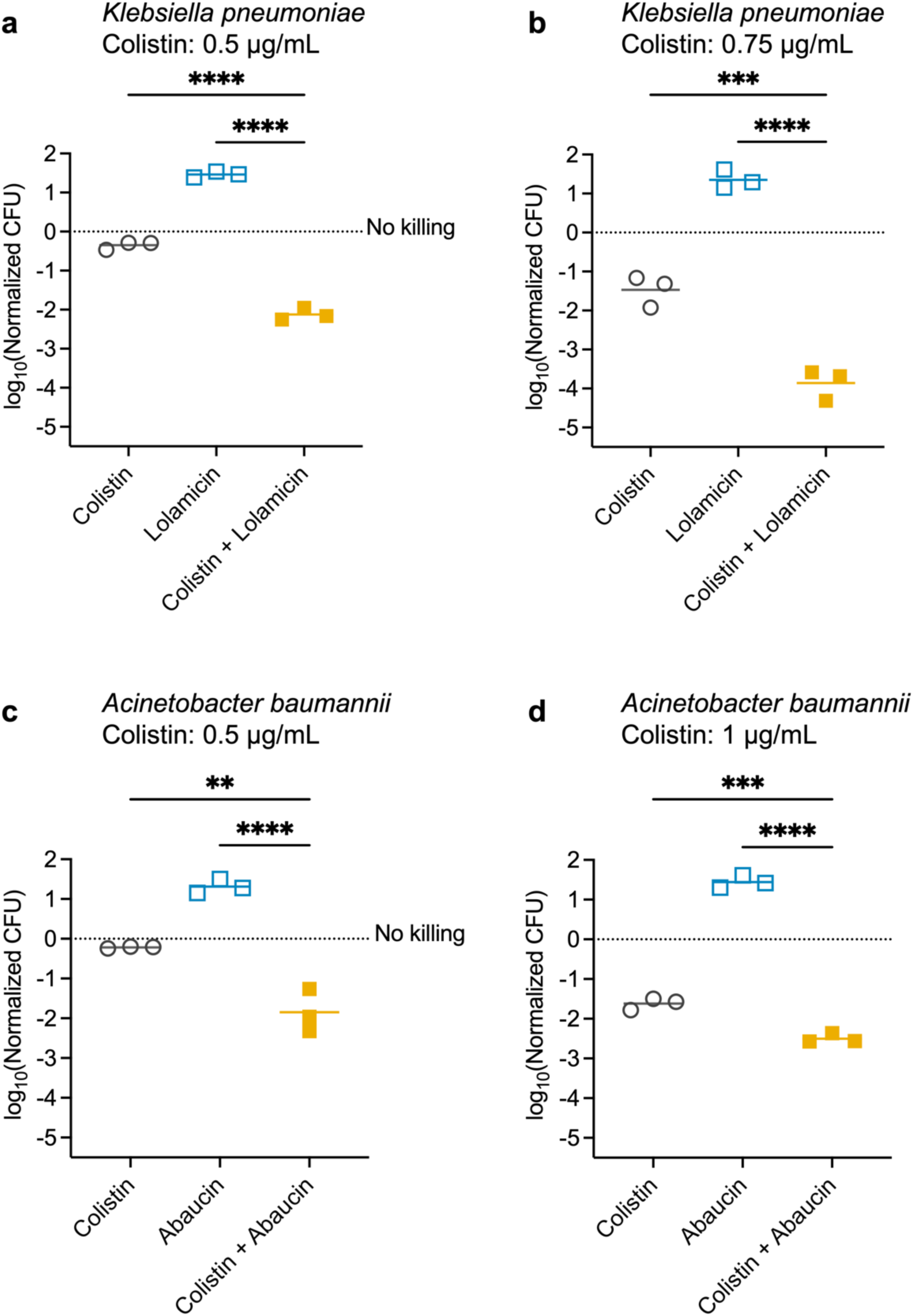
The synergistic effect of colistin combined with inhibitors of OM lipoprotein biogenesis was conserved across bacterial species. **a, b,** Survival assay of *Klebsiella pneumoniae* after 2 h of treatment with colistin at 0.5 μg/mL (**a**) or 0.75 μg/mL (**b**) in combination with 0.25 μg/mL lolamicin, an inhibitor of the LolCDE complex. **c, d,** Survival assay of *Acinetobacter baumannii* after 2 h of treatment with colistin at 0.5 μg/mL (**c**) or 1 μg/mL (**d**) in combination with 32 μg/mL abaucin (MIC, > 32 µg/mL), an inhibitor of the LolDF complex. For **a–d**, three independent biological replicates were performed. Statistical significance was assessed using one-way ANOVA followed by Tukey’s multiple comparisons test. **, *p* < 0.01; ***, *p* < 0.001; ****, *p* < 0.0001.

**Extended Data Fig. 8.**
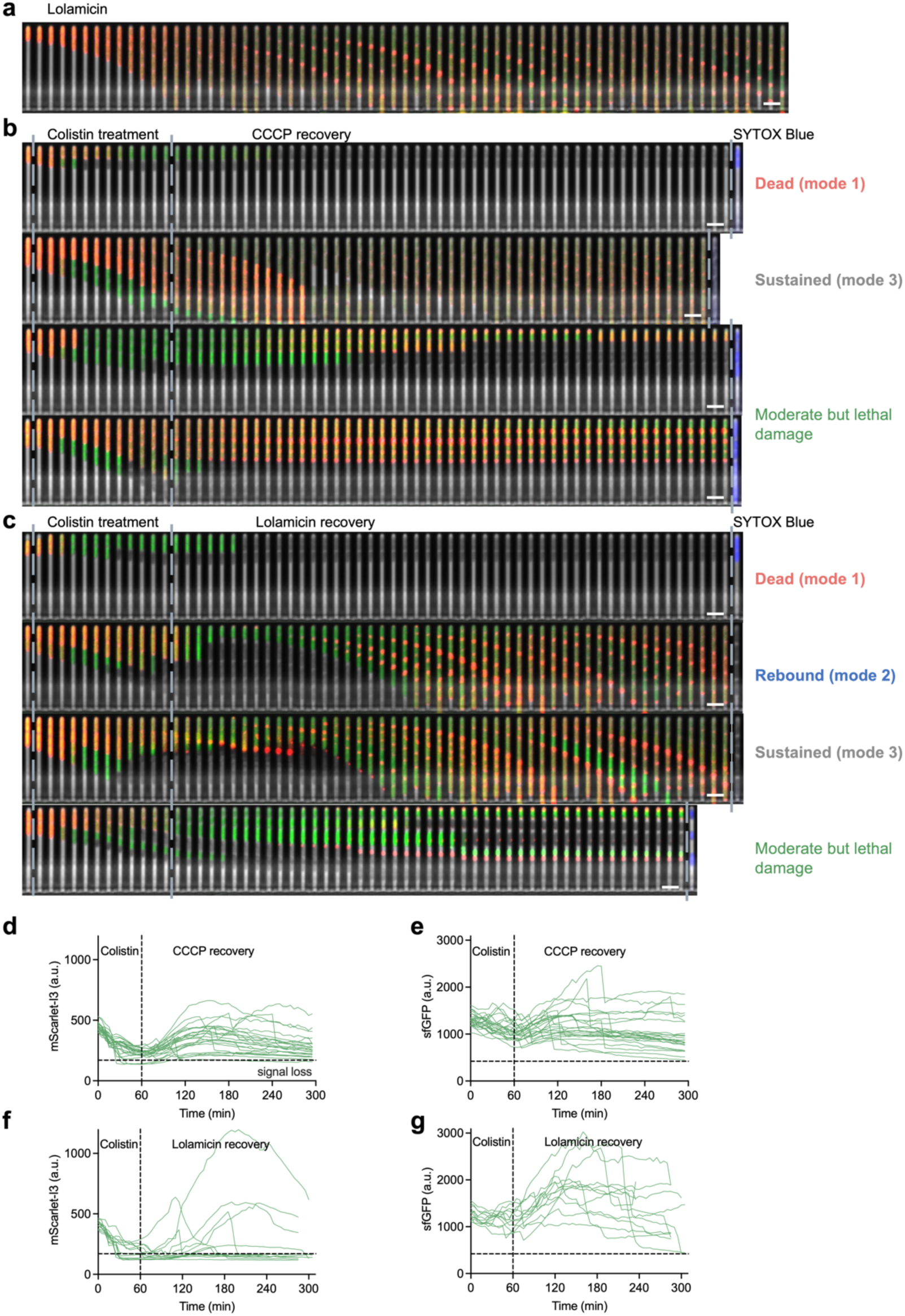
Representative results from microfluidic experiments of Figure 4. **a,** *E. coli* cells were continuously cultured in the microfluidic device with LB containing 0.25 µg/mL lolamicin and showed normal growth. **b–g,** Under the experimental conditions shown in Fig. 4c**–f**, another cell fate was observed. At the end of the experiment, although the green fluorescence did not disappear completely, cells failed to grow and were positive for SYTOX Blue staining. This state was defined as moderate but lethal damage. **b,** Representative single-cell traces corresponding to CCCP addition during recovery phase shown in Fig. 4c, d**. c,** Representative single-cell traces corresponding to lolamicin treatment during recovery phase shown in Fig. 4e, f. **d, e,** Cells exhibiting moderate but lethal damage under the experimental conditions shown in Fig. 4c, d (n = 23, proportion = 8.6%). **f, g,** Cells exhibiting moderate but lethal damage under the experimental conditions shown in Fig. 4e, f (n = 12, proportion = 3.4%). For **a–c**, images were acquired every 5 min. Scale bar, 5 µm. For **d–g**, each curve represented one cell.

**Extended Data Fig. 9.**
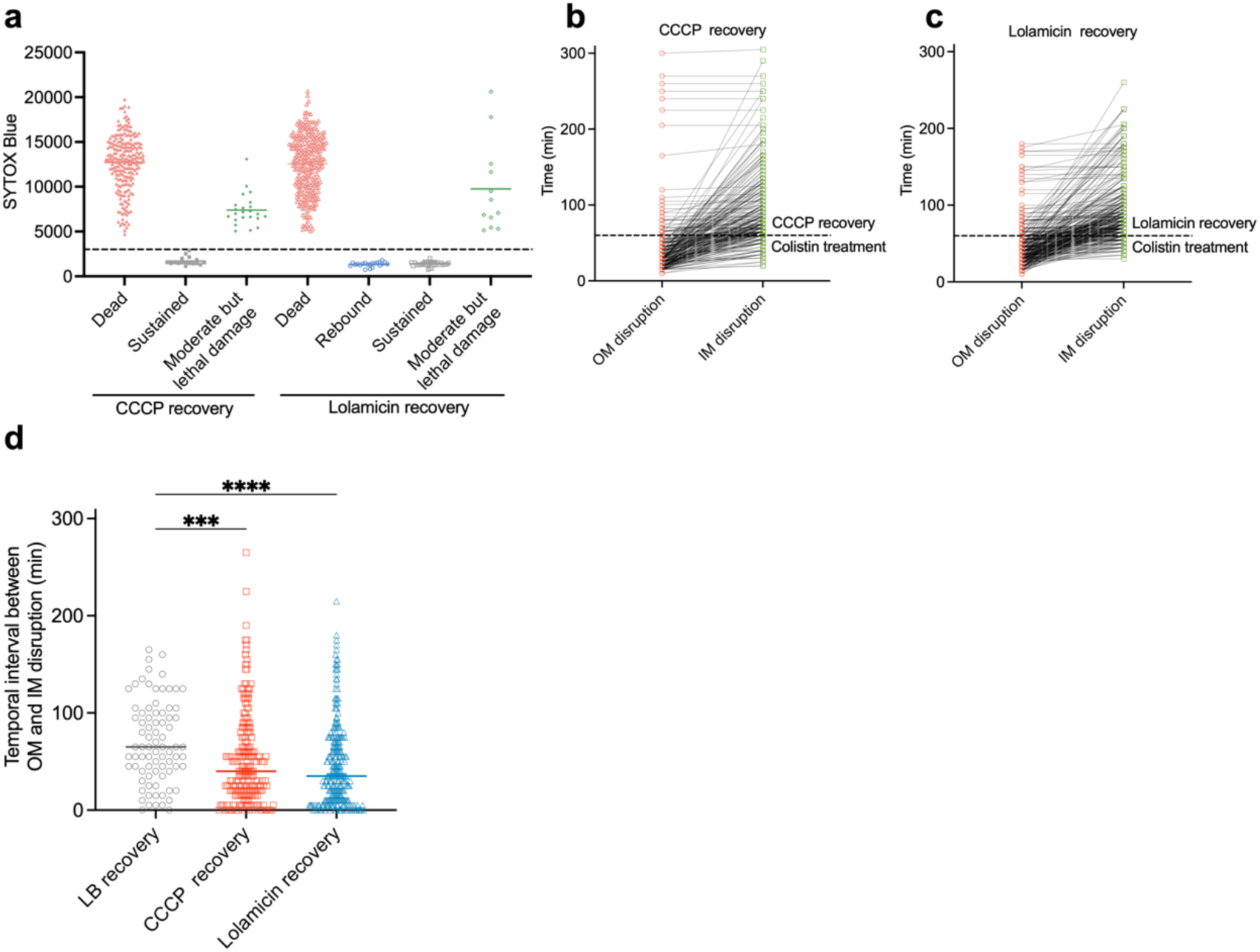
Inhibiting OM repair after colistin treatment accelerated cell death. **a,** At the end of the experiment, cell viability was determined by SYTOX Blue staining. Quantification of SYTOX Blue fluorescence intensity in cells with different fates were shown. The dashed line indicated the threshold to identify positive cells as dead cells. Temporal distributions of the onset of complete OM disruption and the corresponding onset of IM disruption, during cell recovery with CCCP was shown in panel **b,** or lolamicin was presented panel **c**. **d,** Quantification of temporal interval between OM and IM disruption, for **Extended Data** Fig. 3b and **Extended Data** Fig. 9b, c. For **d**, Kruskal–Wallis test followed by Dunn’s multiple comparisons test was used. *** *p* < 0.001; **** *p* < 0.0001.

