## Supplementary Materials for "Membrane depolarization overcomes heterogeneous polymyxin tolerance by inhibiting outer membrane repair"

### Supplementary Materials for Tan et al. Membrane depolarization overcomes heterogeneous polymyxin tolerance by inhibiting outer membrane repair

- Supplementary Figures 1~5
- Supplementary Tables 1~4
- Supplementary Notes 1~3

### Supplementary Figures and Captions

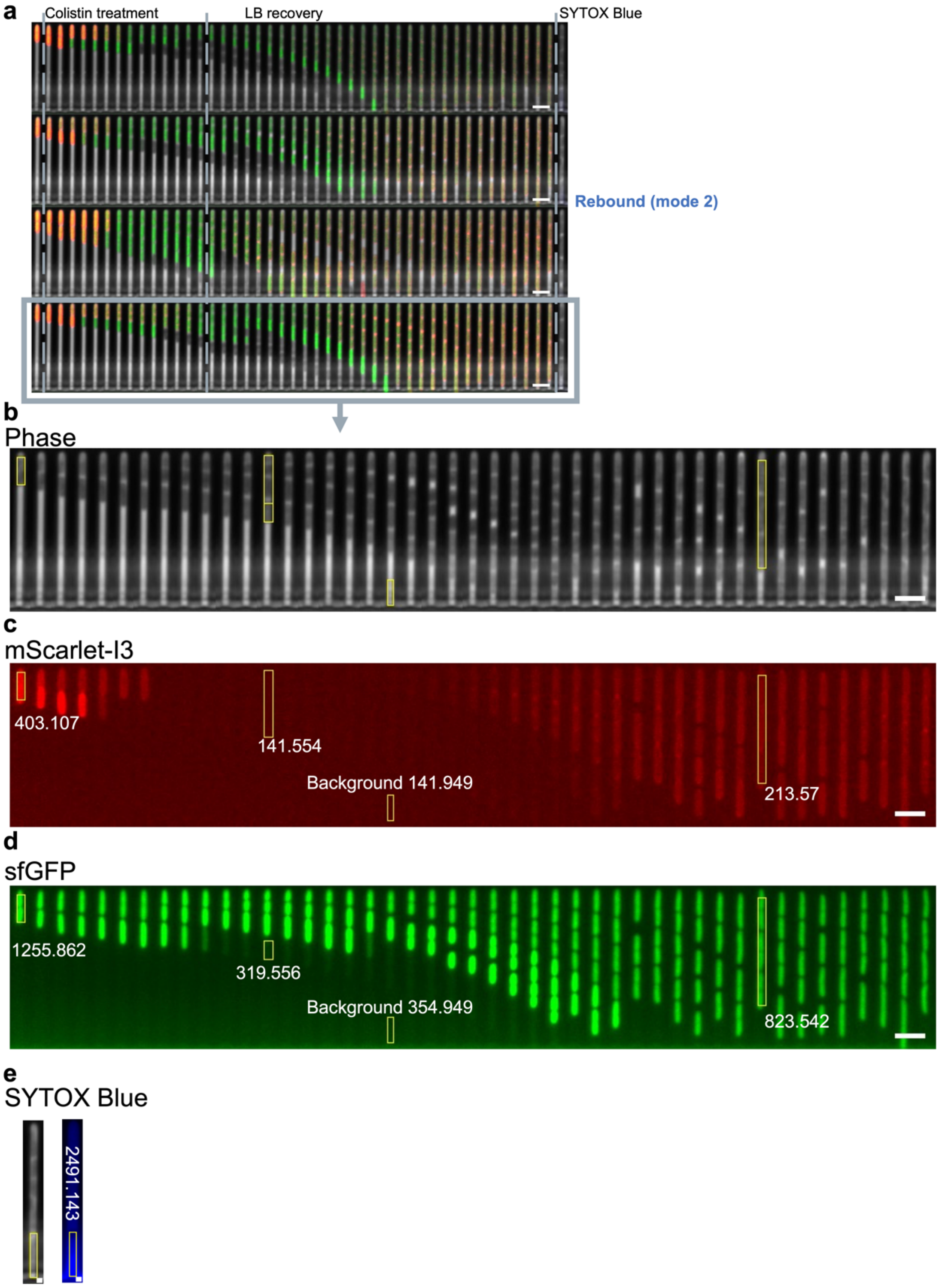


**Supplementary Fig 1 Additional representative examples of mode 2 cells, and determination of fluorescence signal thresholds. a,** Additional representative traces of mode 2 cells from **Figure. 2e, f**. For image readability, and accurately reflecting the experimental observations, the display ranges of the red, green and blue fluorescence channels were set to 170–450 a.u., 420–4,000 a.u. and 2,000–20,000 a.u., respectively.

**b–e,** Zoom-in views of each fluorescence channel for the traces shown at the bottom of panel **a**. The mean signal intensity within the yellow box was indicated. **b,** Phase-contrast images. **c,** Red fluorescence channel reflecting OM integrity. The contrast was set to 0–450 a.u., so that all signals were clearly displayed. The red fluorescence signal disappeared first and then gradually reappeared. A threshold of 1.2 times the background fluorescence intensity, corresponding to 170 a.u., was used to define negative cells as complete OM disruption. **d,** Green fluorescence channel reflecting IM integrity. The contrast was set to 0–1,500 a.u., so that all signals were clearly displayed. A threshold of 1.2 times the background fluorescence intensity, corresponding to 420 a.u., was used to define negative cells as complete IM disruption. **e,** SYTOX Blue staining to indicate cellular death. The contrast was set to 0–3,000 a.u., so that all signals are clearly displayed. A threshold of 1.2 times the background fluorescence intensity, corresponding to 3,000 a.u., was used to identify positive cells as dead cells. For **a–d**, scale bars, 5 μm; for **e**, scale bar, 1 μm. For **a–d**, images were acquired every 5 min.

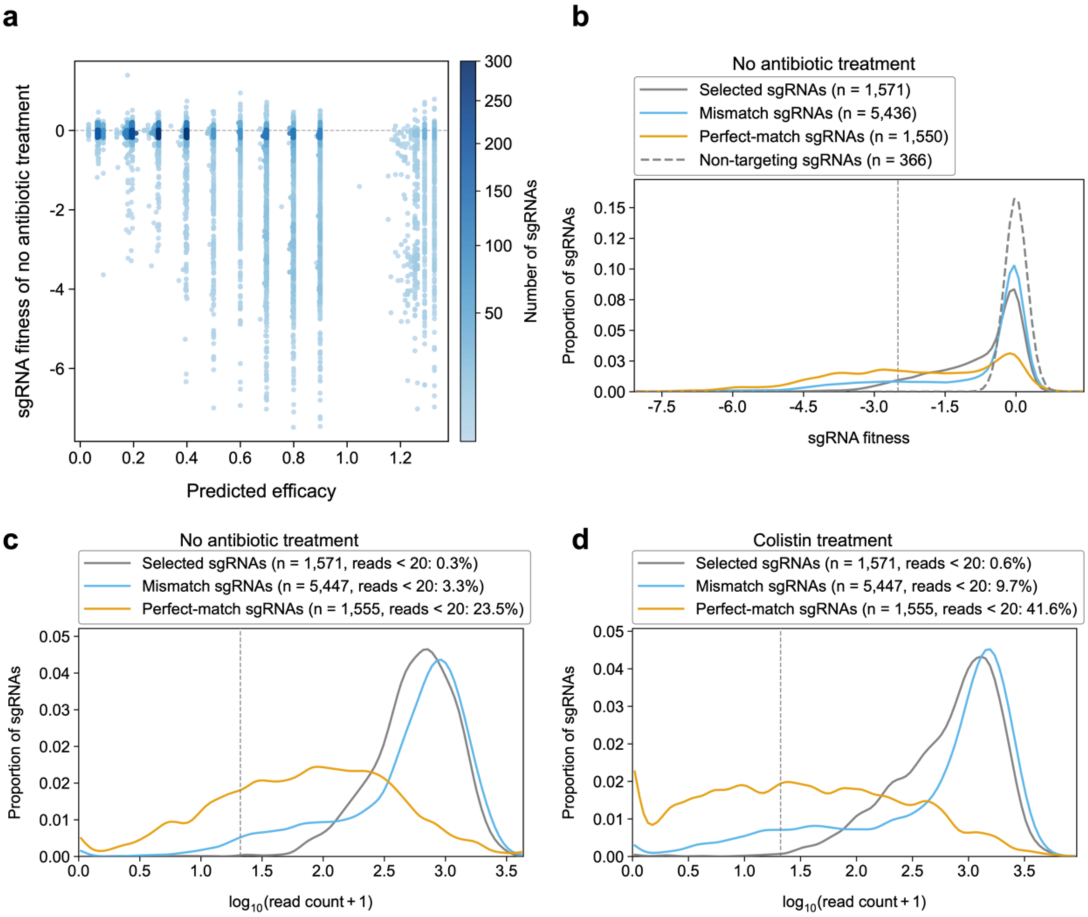

a
sgRNA fitness of no antibiotic treatment
0
-2
-4
-6
0.0 0.2 0.4 0.6 0.8 1.0 1.2
Predicted efficacy
300
250
200
150
100
50
Number of sgRNAs
b
No antibiotic treatment
Selected sgRNAs (n = 1,571)
Mismatch sgRNAs (n = 5,436)
Perfect-match sgRNAs (n = 1,550)
Non-targeting sgRNAs (n = 366)
Proportion of sgRNAs
0.15
0.12
0.10
0.08
0.05
0.03
0.00
-7.5 -6.0 -4.5 -3.0 -1.5 0.0
sgRNA fitness
c
No antibiotic treatment
Selected sgRNAs (n = 1,571, reads < 20: 0.3%)
Mismatch sgRNAs (n = 5,447, reads < 20: 3.3%)
Perfect-match sgRNAs (n = 1,555, reads < 20: 23.5%)
Proportion of sgRNAs
0.05
0.04
0.03
0.02
0.02
0.01
0.00
0.0 0.5 1.0 1.5 2.0 2.5 3.0 3.5
$\log_{10}$(read count + 1)
d
Colistin treatment
Selected sgRNAs (n = 1,571, reads < 20: 0.6%)
Mismatch sgRNAs (n = 5,447, reads < 20: 9.7%)
Perfect-match sgRNAs (n = 1,555, reads < 20: 41.6%)
Proportion of sgRNAs
0.05
0.04
0.03
0.02
0.02
0.01
0.00
0.0 0.5 1.0 1.5 2.0 2.5 3.0 3.5
$\log_{10}$(read count + 1)

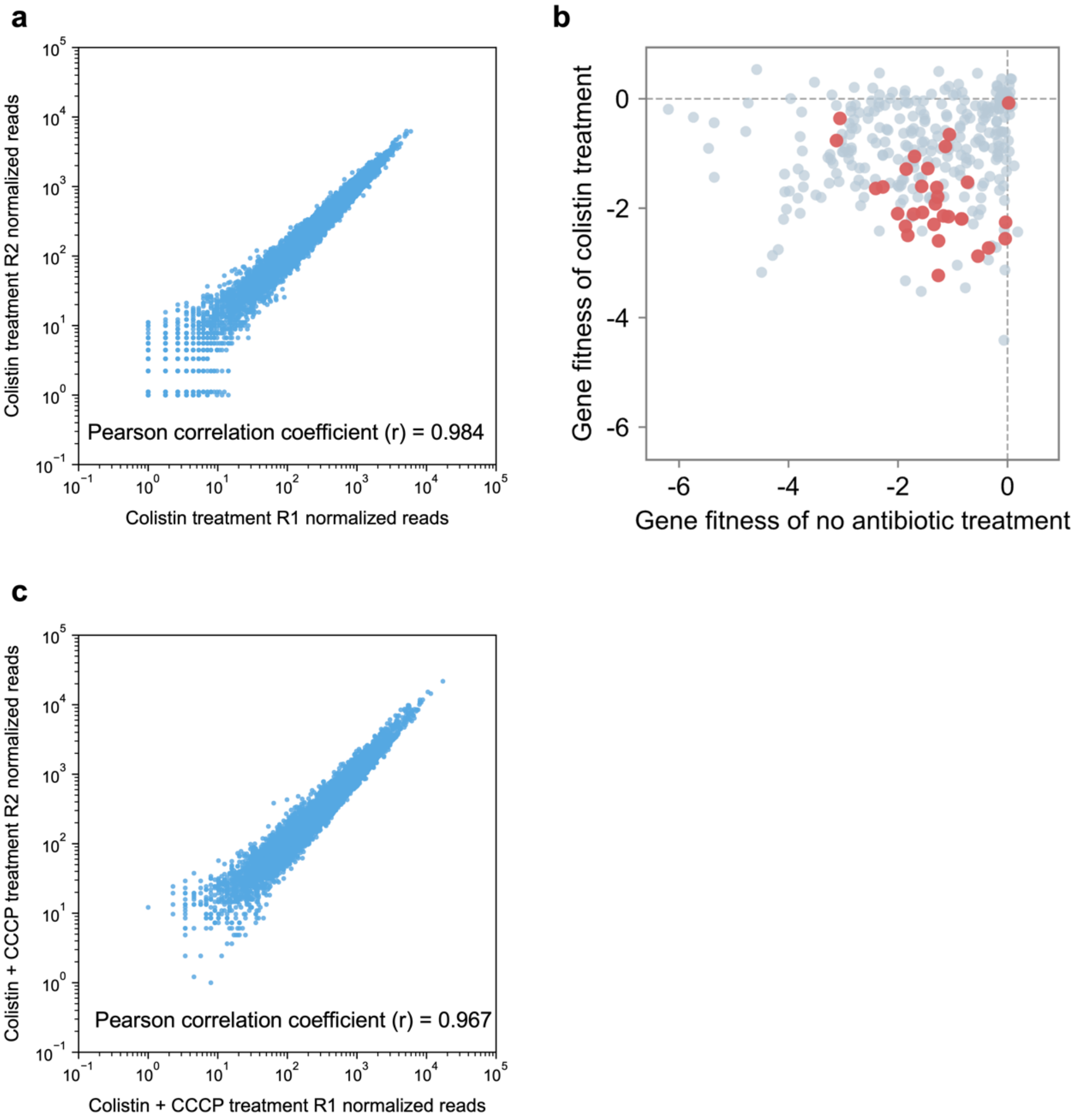


**Supplementary Fig. 3 Reliability of the genetic screening experiments. A,** Consistency between the two biological replicates of the screen shown in **Fig. 3b**. **b,** Poor correlation between gene fitness values under untreated and colistin-treated conditions. Each point represented an essential gene (n = 313; Spearman’s $\rho = 0.199$, $p = 0.000398$). Red points indicate essential genes listed in **Supplementary Table 1** (n = 31; Spearman’s $\rho = -0.306$, $p = 0.0945$). **c,** Consistency between the two biological replicates of the screen shown in **Fig. 3c**.

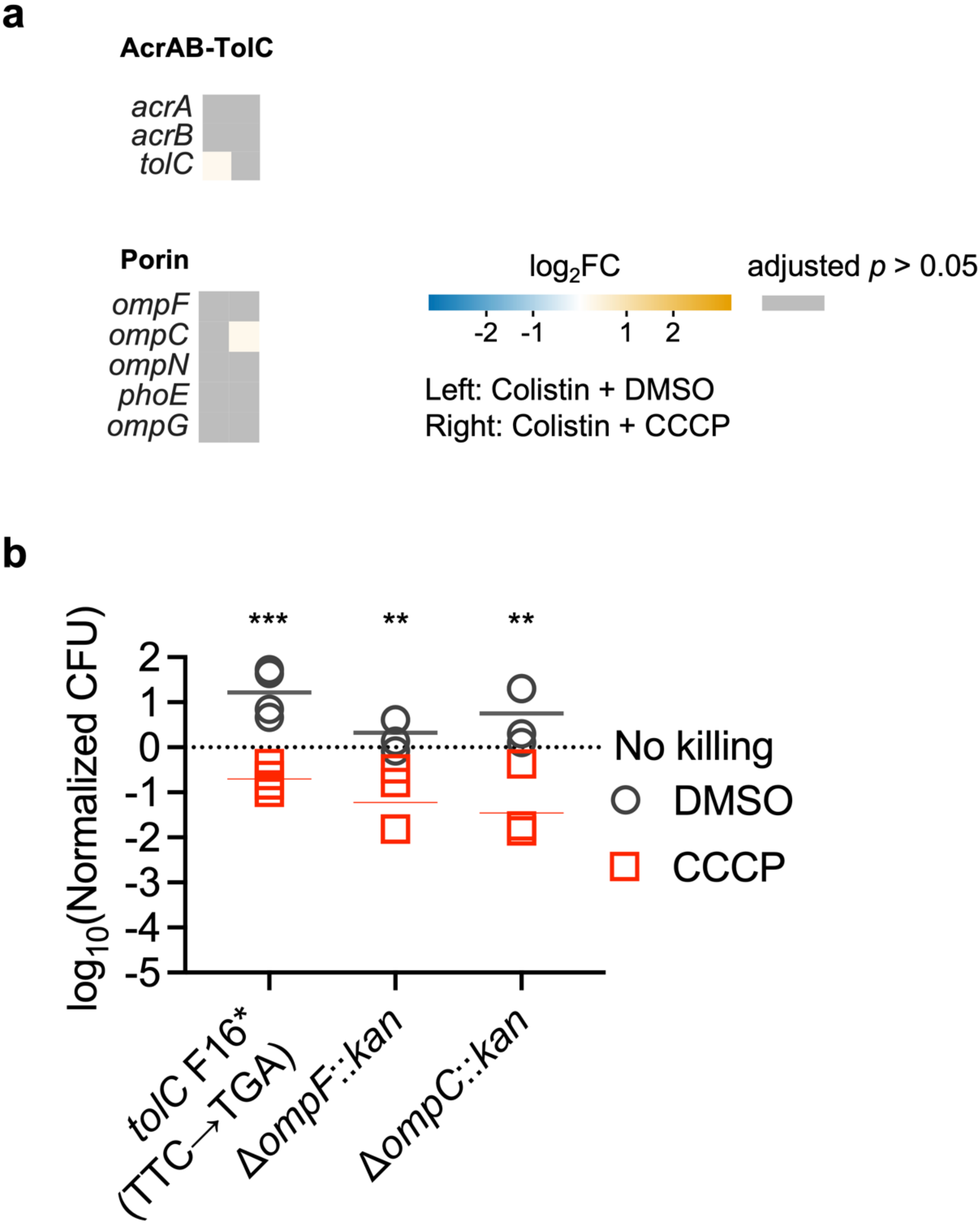


**Supplementary Fig. 4 Depolarization enhanced bacterial susceptibility to colistin independently of efflux pumps and porins. a,** Detailed results for efflux pumps and porins from the genetic screen shown in **Fig. 3b, c**. **b,** Survival assay of *E. coli* mutants defective in efflux-pump or porin function following treatment with 0.25 μg/mL colistin for 2 h in the presence of 20 μM CCCP (n = 4). For **b**, two-tailed unpaired *t*-tests were used. ** $p < 0.01$; **** $p < 0.0001$.

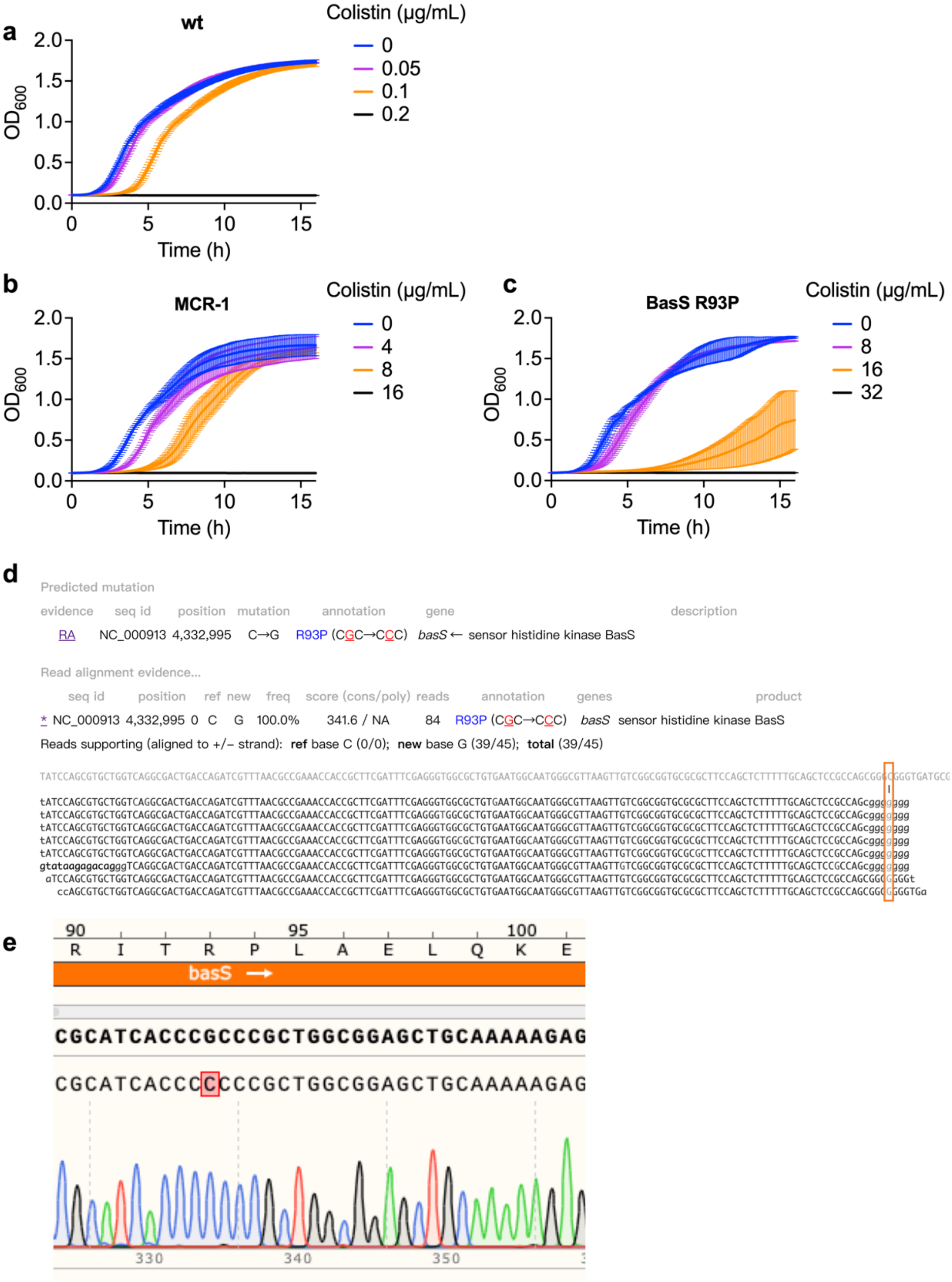


**Supplementary Fig. 5 The BasS R93P mutation and an MCR-1-expressing plasmid conferred high-level colistin resistance. A,** MIC determination for the wild-type *E. coli* strain, with an MIC of 0.2 μg/mL. **b,** MIC determination for the *E. coli* strain carrying an MCR-1-expressing plasmid, with an MIC of 16 μg/mL. **c,** MIC determination for the *E. coli* strain harboring the BasS R93P mutation, with an MIC of 32 μg/mL. **d,** A colistin-resistant strain was obtained through continuous laboratory evolution. Whole-genome resequencing identified the sole BasS R93P (CGC→CCC) mutation in this strain, which was subsequently used for the MIC determination shown in panel **c.** **e,** PCR amplification and Sanger sequencing of the *basS* gene in the strain shown in panel **d** confirmed the BasS R93P mutation (CGC→CCC). For **a–c**, three independent biological replicates were performed, and data were presented as mean ± SD.

### Supplementary Tables

**Supplementary Table 1 Genes associated with the biosynthesis of three major OM-specific components.** Including LPS synthesis, OM lipoprotein synthesis, and anchoring of the OM to peptidoglycan. The gene list was used in the analysis for **Fig. 3b, 3c**, **Extended Fig. 4a** and **Supplementary Fig. 4b**.

| Gene name | Pathway | |
| --- | --- | --- |
| *lpxP* | LPS biosynthesis | Lipid A biosynthesis |
| *lpxH* | LPS biosynthesis | Lipid A biosynthesis |
| *lpxM* | LPS biosynthesis | Lipid A biosynthesis |
| *lpxL* | LPS biosynthesis | Lipid A biosynthesis |
| *lpxT* | LPS biosynthesis | Lipid A biosynthesis |
| *lpxK* | LPS biosynthesis | Lipid A biosynthesis |
| *lpxD* | LPS biosynthesis | Lipid A biosynthesis |
| *lpxB* | LPS biosynthesis | Lipid A biosynthesis |
| *lpxA* | LPS biosynthesis | Lipid A biosynthesis |
| *lpxC* | LPS biosynthesis | Lipid A biosynthesis |
| *hldE* | LPS biosynthesis | Core oligosaccharide biosynthesis |
| *hldD* | LPS biosynthesis | Core oligosaccharide biosynthesis |
| *gmhB* | LPS biosynthesis | Core oligosaccharide biosynthesis |
| *gmhA* | LPS biosynthesis | Core oligosaccharide biosynthesis |
| *waaZ* | LPS biosynthesis | Core oligosaccharide biosynthesis |
| *kdsD* | LPS biosynthesis | Core oligosaccharide biosynthesis |
| *kdsC* | LPS biosynthesis | Core oligosaccharide biosynthesis |
| *kdsB* | LPS biosynthesis | Core oligosaccharide biosynthesis |
| *kdsA* | LPS biosynthesis | Core oligosaccharide biosynthesis |
| *waaU* | LPS biosynthesis | Core oligosaccharide biosynthesis |
| *waaS* | LPS biosynthesis | Core oligosaccharide biosynthesis |
| *waaR* | LPS biosynthesis | Core oligosaccharide biosynthesis |
| *waaJ* | LPS biosynthesis | Core oligosaccharide biosynthesis |
| *waaG* | LPS biosynthesis | Core oligosaccharide biosynthesis |
| *waaB* | LPS biosynthesis | Core oligosaccharide biosynthesis |
| *glf* | LPS biosynthesis | Core oligosaccharide biosynthesis |
| *waaF* | LPS biosynthesis | Core oligosaccharide biosynthesis |
| *waaC* | LPS biosynthesis | Core oligosaccharide biosynthesis |
| *waaA* | LPS biosynthesis | Core oligosaccharide biosynthesis |
| *waaY* | LPS biosynthesis | Core oligosaccharide biosynthesis |
| *waaQ* | LPS biosynthesis | Core oligosaccharide biosynthesis |
| *waaH* | LPS biosynthesis | Core oligosaccharide biosynthesis |
| *waaP* | LPS biosynthesis | Core oligosaccharide biosynthesis |
| *wbbK* | LPS biosynthesis | O-antigen biosynthesis |
| *wbbJ* | LPS biosynthesis | O-antigen biosynthesis |
| *wbbI* | LPS biosynthesis | O-antigen biosynthesis |
| *wbbH* | LPS biosynthesis | O-antigen biosynthesis |
| *wzzB* | LPS biosynthesis | O-antigen biosynthesis |
| *rffG* | LPS biosynthesis | O-antigen biosynthesis |
| *rfbD* | LPS biosynthesis | O-antigen biosynthesis |
| *rfbC* | LPS biosynthesis | O-antigen biosynthesis |
| *rfbB* | LPS biosynthesis | O-antigen biosynthesis |
| *rfbA* | LPS biosynthesis | O-antigen biosynthesis |
| *waaL* | LPS biosynthesis | O-antigen biosynthesis |
| *msbA* | LPS biosynthesis | LPS transport |
| *lptG* | LPS biosynthesis | LPS transport |

| | | |
|---|---|---|
| *lptF* | LPS biosynthesis | LPS transport |
| *lptB* | LPS biosynthesis | LPS transport |
| *lptE* | LPS biosynthesis | LPS transport |
| *lptD* | LPS biosynthesis | LPS transport |
| *lptC* | LPS biosynthesis | LPS transport |
| *lptA* | LPS biosynthesis | LPS transport |
| *lptM* | LPS biosynthesis | LPS transport |
| *yajC* | Sec-dependent protein translocation | |
| *secD* | Sec-dependent protein translocation | |
| *secB* | Sec-dependent protein translocation | |
| *secA* | Sec-dependent protein translocation | |
| *secE* | Sec-dependent protein translocation | |
| *secF* | Sec-dependent protein translocation | |
| *secG* | Sec-dependent protein translocation | |
| *secY* | Sec-dependent protein translocation | |
| *lspA* | OM Lipoprotein biogenesis | |
| *lnt* | OM Lipoprotein biogenesis | |
| *lgt* | OM Lipoprotein biogenesis | |
| *lolE* | OM Lipoprotein biogenesis | |
| *lolD* | OM Lipoprotein biogenesis | |
| *lolC* | OM Lipoprotein biogenesis | |
| *lolB* | OM Lipoprotein biogenesis | |
| *lolA* | OM Lipoprotein biogenesis | |
| *tolR* | OM-peptidoglycan tethering | |
| *tolQ* | OM-peptidoglycan tethering | |
| *tolB* | OM-peptidoglycan tethering | |
| *tolA* | OM-peptidoglycan tethering | |
| *pal* | OM-peptidoglycan tethering | |
| *ompA* | OM-peptidoglycan tethering | |
| *lpp* | OM-peptidoglycan tethering | |

### Supplementary Table 2 Strains used in this work

| Strain | Characteristics | Source |
| --- | --- | --- |
| *Escherichia coli* K-12 BW25113 | | CICC 23872 |
| *Klebsiella pneumoniae* | | ATCC BAA-1144 |
| *Acinetobacter baumannii* | | ATCC BAA-747 |
| *E. coli* K-12 BW25113 *attB*::*dCas9* | *Escherichia coli* K-12 BW25113 carrying a dCas9 expression cassette integrated at the HK022 attachment site | This study |
| *E. coli* DH5α | | Shanghai Weidi Biotechnology Co., Ltd., Shanghai, China |
| *E. coli* DH10B | | Beijing Biomed Gene Technology Co., Ltd., Beijing, China |
| *E. coli* K-12 BW25113 *tolC* F16* (TTC→TGA) | Premature termination of *tolC* translation at codon 16 | Zheng Y, et al., (2024). Nat Commun. |
| *E. coli* K-12 BW25113 *ΔompF*::*kan* | *ompF* deletion mutant carrying a kanamycin-resistance cassette | Keio collection, Baba T, et al., (2006). Mol Syst Biol. |
| *E. coli* K-12 BW25113 *ΔompC*::*kan* | *ompC* deletion mutant carrying a kanamycin-resistance cassette | Keio collection, Baba T, et al., (2006). Mol Syst Biol. |
| *E. coli* K-12 BW25113 Bass R93P | BasS R93P amino acid substitution | This study |

### Supplementary Table 3 Plasmids used in this work

| Plasmid | Characteristics | Source |
| --- | --- | --- |
| pmod3_*tisB* | lac promoter-driven expression of TisB, p15A, $Amp^R$ | This study |
| viBac | Fluorescent $V_m$ probe | Ref. 3 |
| eViBac_ind | pBAD promoter-driven expression of a fluorescent $V_m$ probe, ColE1, $Cm^R$ | This study |
| NCviBac | viBac lacking the N-terminal membrane-targeting sequence, cannot function as a $V_m$ probe, ColE1, $Cm^R$ | This study |
| eViBac_con | Constitutive expression of a fluorescent $V_m$ probe driven by the J23101 promoter, ColE1, $Cm^R$ | This study |
| pmod_*dsbA_mScarlet_sfgfp* | Constitutive expression of a membrane damage probe driven by the J23111 promoter, p15A, $Amp^R$ | This study |
| pOSIP-HK022 | Integrates *dCas9* gene at the attB site via HK022 integrase, functional elements can be removed through FRT sites after integration, temperature-sensitive origin of replication, $Kan^R$ | addgene plasmid #45978 |
| pE-FLP | FLP recombinase expression plasmid for recombination between FRT sites; temperature-sensitive origin of replication; $Amp^R$ | addgene plasmid #182740 |
| pTargetF | sgRNA expression plasmid, p15A, $Amp^R$ | This study |
| pmod3_*lpp_mScarlet_sfgfp* | lac promoter-driven expression, localization of Lpp via mScarlet, p15A, $Amp^R$ | This study |
| pmod3_*mcr-1* | lac promoter-driven expression of the colistin resistance gene *mcr-1*, p15A, $Amp^R$ | This study |

### Supplementary Notes

#### Supplementary Note 1:

#### Limited sensitivity of fluorescent proteins for detecting membrane damage

In this study, we used a dual-color fluorescent protein reporter system, in which loss of red and green fluorescence signal served as readouts for OM and IM damage, respectively. However, because fluorescent proteins are relatively large molecules (approximately 20–30 kDa), early or mild membrane damage may not cause detectable leakage of these reporters[3, 4], potentially limiting the sensitivity of our membrane damage monitoring method.

One relevant example is the “moderate but lethal damage” phenotype, which was exclusively observed during the recovery phase in a subpopulation exposed to persistently administered OM repair inhibitors (CCCP and lolamicin). These cells did not divide and exhibited positive signal for SYTOX Blue staining, yet retained green fluorescence and, and in some cases, red fluorescence (**Extended Data Fig. 8b–g and 9a**). We speculate that these cells had biologically fatal OM damage followed by lethal IM damage during colistin treatment. However, the damage was insufficient to cause complete loss of red or green fluorescence. Because the OM repair inhibitors were present throughout the subsequent recovery phase, these cells failed to repair the damaged OM, while reporter protein expression persisted. Meanwhile, colistin removal during recovery phase prevented further drug-induced membrane damage and complete leakage of fluorescent proteins. Together, these two factors have allowed red and green fluorescence to accumulate in non-dividing cells that ultimately died (**Extended Data Fig. 8d–g**).

By contrast, during recovery phase without OM repair inhibitors (**Fig. 2**), membrane damage was either repaired or too severe to be reversed, resulting in complete resilience or loss of reporter fluorescence. Hence, this “moderate but lethal damage” subpopulation observed exclusively under continuous exposure to OM repair inhibitors may represent an alternative fate of mode 2/3 cells, which would otherwise retain the capacity to repair the damaged OM during recovery in the absence of persistent OM repair inhibition. Indeed, the proportions of mode 2/3 cells were markedly reduced during recovery in the presence of CCCP or lolamicin (**Fig. 4c–f**). Thus, owing to the inherent sensitivity limitations of our reporter system, under some conditions, membrane integrity may already be compromised even when red and green fluorescence is only partially lost.

Fluorogen-activating proteins (FAPs) offer a potential strategy for improving the sensitivity of our method to surveil membrane damage dynamics in living cells under physiological conditions. FAPs become fluorescent upon non-covalent binding to a fluorogenic ligand. If FAPs are expressed exclusively in the periplasm and a small membrane-impermeant dye, such as MG-2p, is added to the culture medium[5], even mild OM damage may allow the dye to cross the OM more rapidly and generate fluorescence upon binding to FAPs. However, the signal may persist after OM integrity is restored rather than disappearing immediately. More effective tools therefore remain urgently needed and require further development, implementation and refinement.

#### Supplementary Note 2:

##### The contributions of spontaneous or colistin-triggered IM disruption to bacterial killing

In contrast to OM damage, which could still be repaired, IM disruption was irreversible and determined the ultimate cell fate (**Fig. 2**). A key question concerns the mechanism underlying the IM disruption during colistin treatment. An elegant model proposed that colistin killed bacterial cells via targeting LPS in the IM, thereby causing lethal IM disruption[6, 7]. This model was established using spheroplasts lacking the OM and demonstrated that colistin required IM-localized LPS to exert its bactericidal activity, even though the amount of LPS in the IM was only approximately 1% of that in the OM[6].

In the present study, however, real-time tracking of living bacterial cells in our microfluidic system revealed that IM disruption following OM damage frequently occurred even after colistin removal and contributed substantially to cell death, suggesting a spontaneous, potentially colistin-independent process. For instance, among mode 1 cells that ultimately died (**Fig. 2d-f**), 81.25% retained full IM integrity at the time of colistin removal but subsequently exhibited lethal IM disruption during the colistin-free recovery phase (**Extended Data Fig. 3b**).

These findings suggested a potential discrepancy between the two studies, although the experimental conditions differed substantially. Sabnis et al. continuously exposed fragile *Escherichia coli* spheroplasts to a relatively high concentration of colistin (4 μg/mL) for 8 hours. Detectable damage emerged at least 2 h after treatment, as indicated by a gradual decrease in $OD_{600}$ or an increase in IM permeability measured by propidium iodide staining. By contrast, we exposed intact living cells to a lower concentration of colistin (1 μg/mL) for a shorter duration (70 minutes) in the microfluidic device, followed by colistin removal to allow recovery (**Fig. 2c**). Even under these milder conditions, in mode 1 cells, which were ultimately killed, the temporal interval between OM and IM damage was only 70.18 minutes (**Extended**

**Data Fig. 3d**), substantially shorter than the timescale reported for colistin-dependent IM disruption process in spheroplasts. Moreover, after colistin removal, when cells were exposed to the OM repair inhibitor lolamicin, which provided a more controlled setting for assessing potentially colistin-independent IM disruption in the absence of OM integrity, this interval decreased further to 44.66 minutes (**Extended Data Fig. 9d**).

These observations highlight the role for the OM in protecting IM structural integrity in Gram-negative bacteria. This protection may arise from the anchoring of OM to the cell wall, which helps resisting cytoplasmic turgor pressure[8, 9]. Indeed, knocking down *lpp*, whose product is responsible to anchoring OM to cell wall, gave rise to enhanced colistin susceptibility in a $V_m$-dependent manner (**Extended Data Fig. 4**). Hence, we propose that in living bacterial cells, the bactericidal activity of colistin is primarily mediated by a spontaneous IM disruption process following drug-triggered OM damage that cannot be repaired in time. IM-localized LPS may also contribute to bacterial killing as a colistin target, but its quantitative contribution needs further investigation.

We note that, as discussed in **Supplementary Note 1**, however, the apparent occurrence of IM damage after colistin removal may alternatively reflect the limited sensitivity of the fluorescent reporters used to detect membrane damage, rather than the exact onset timing of IM damage. Improved tools and experimental approaches are therefore urgently needed to clarify the respective contributions of OM and IM damage to colistin-induced lethality under physiological conditions.

#### Supplementary Note 3:

##### The dual role of LPS as either a structural component of the OM or a colistin binding site

The OM is an asymmetric structure composed of LPS, lipids, lipoproteins, and integral OM proteins, with LPS serving as a key structural component[10, 11]. LPS supply is therefore essential for repairing OM damage and can promote colistin tolerance. Conversely, the negatively charged phosphate groups in lipid A of LPS provide the initial binding sites for colistin, a positively charged antibiotic that targets Gram-negative bacteria[6, 7, 12-14]. This interaction enables subsequent insertion of colistin’s hydrophobic moiety into the membrane, thereby disrupting OM integrity[12, 15]. Thus, LPS supply also replenishes colistin-binding sites and can promote susceptibility[13]. These opposing roles complicate efforts to define the contribution of LPS to colistin-mediated killing.

In this study, we found that LPS synthesis and proper localization contribute to OM repair. In a CRISPRi screen performed under colistin treatment, perturbation of LPS synthesis or transport markedly reduced bacterial tolerance to colistin (**Fig. 3b and Extended Data Fig. 4**). In contrast, when we performed the screen in the presence of 50 µM CCCP to inhibit OM repair (hereafter referred to as the OM-repair-inhibiting screen), the same perturbations increased cellular fitness under colistin treatment (**Fig. 3c and Extended Data Fig. 4**). These observations reflect the dual role of LPS in colistin-mediated killing. When OM repair is crucial for recovery from membrane damage, restricting LPS supply impairs the OM repair process, thus increases colistin susceptibility. By contrast, when OM repair is blocked by CCCP, however, the initial abundance of OM-localized LPS may become a more important determinant of colistin binding and activity. Under these conditions, genetically inhibiting LPS supply before colistin treatment can enhance tolerance.

A key question is therefore which conditions favor one role of LPS over the other. A recent study reported that inhibition of LPS synthesis (CHIR-090), or LPS transport (G907), improved cell survival during treatment with high concentrations of polymyxin B that produced 4–5-$\log_{10}$ reduction in survived cells[13]. We speculate that under high concentrations of polymyxin B, extensive envelope damage may overwhelm the capacity for repair, diminishing the contribution of OM repair to survival. In contrast, in our study when testing CHIR-090 and G907 in combination with a lower colistin dose that produced a 1–2-$\log_{10}$ reduction in viable cells, OM repair contributed to colistin tolerance (**Fig. 3**). Consistent with this interpretation, as the colistin concentration increased, their synergistic effects with colistin progressively weakened (**Extended Data Fig. 6a, b, d, e**). Nevertheless, using CHIR-090 and G907 to inhibit OM repair after colistin treatment still resulted in substantial bactericidal activity (**Fig. 4b; Extended Data Fig. 6g**). This finding suggests that temporally separating colistin exposure from LPS inhibition can help disentangle the opposing roles of LPS supply, minimizing the effect of binding target depletion during colistin treatment while maximizing the inhibition of subsequent OM repair. Together, these observations suggest that, although LPS is essential for OM structure, it also serves as a colistin-binding site that contributes to killing. A reduction in the abundance of LPS in the OM may therefore, favor bacterial tolerance to colistin under some conditions[13], particularly at high colistin concentrations that cause extensive bacterial killing. Consequently, simply co-administering CHIR-090 or G907 with colistin may not consistently improve treatment outcomes. Optimized dosing regimens, such as sequential administration of colistin followed by LPS biogenesis inhibitors (**Extended Data Fig. 6g**), may offer a more robust strategy for enhancing colistin efficacy.

Compared with LPS synthesis and transport, lipoprotein biogenesis may be a more suitable target for enhancing colistin efficacy, as lipoprotein is only a structural component of OM without serving as colistin-binding sites. We therefore evaluated colistin in combination with lolamicin, a lipoprotein biogenesis inhibitor reported to be approaching clinical trials[16]. Lolamicin targets the LolCDE complex, a key transporter involved in moving OM lipoproteins from the IM to the OM[16, 17]. Among the lipoproteins transported through this pathway, Pal and Lpp help to connect the OM to the cell wall and thereby contribute to OM structure[8]. Genetically perturbing LolCDE, Pal or Lpp, impaired OM repair and reduced bacterial tolerance to colistin (**Extended Data Fig. 4**). Notably, in the OM-repair-inhibiting screen, knockdown of *lolCDE* did not show the fitness-increasing phenotype observed upon knockdown of LPS biogenesis genes, including *lpx*, *waa*, and *lpt* pathways (**Fig. 3c; Extended Data Fig. 4**). Additionally, across the conditions tested, lolamicin showed robust synergy with colistin in eradicating both log-phase and stationary-phase bacteria (**Fig. 3f and Extended Data Fig. 6c, f**), as well as inhibiting the growth of colistin-resistance mutants (**Fig. 5d, h**). Moreover, abaucin, an *A. baumannii* lipoprotein biogenesis inhibitor[18, 19], showed robust synergy with colistin in killing *A. baumannii*, despite its relatively modest activity alone (**Extended Data Fig. 7c, d**). Similarly, enterololin, a recently identified small molecule that targets the LolCDE complex in Enterobacteriaceae, also showed strong synergy in vivo with SPR741, a weaker cationic peptide that acts only on the OM[20] Hence, targeting lipoprotein biogenesis impairs OM repair without depleting colistin-binding sites, providing a robust strategy for enhancing colistin efficacy across bacterial growth states and against a variety of critical pathogens.
